# Morphological and Behavioral Analyses Reveal Complex Responses to Cellulose Nanofibers and Venlafaxine in *Ciona* spp

**DOI:** 10.64898/2026.12.02.770758

**Authors:** Antonio Morgillo, Oleg Tolstenkov, Carlo Punta, Laura Riva, Antonietta Spagnuolo, Ilaria Corsi, Marios Chatzigeorgiou, Filomena Ristoratore

## Abstract

Contaminants of emerging concern can impair animal function at concentrations causing few developmental abnormalities, highlighting the need for more sensitive assays, like behavioral analyses, to detect sub-lethal effects overlooked by conventional (eco)toxicity tests. Here, we applied such an approach by investigating the effects of non-oxidized cellulose nanofibers (CNF), TEMPO-oxidized cellulose nanofibers (TOCNF) and the antidepressant venlafaxine (VEN), individually and in mixtures, across multiple life stages of the ascidians *Ciona intestinalis* and *Ciona robusta*. Morphological assessments were integrated with markerless pose estimation and quantitative analyses of larval swimming and adult contractile behavior. CNF and TOCNF produced limited embryonic or juvenile morphological effects in the tested concentration range (0.01–10 µg/mL), whereas VEN (0.1–5 µg/mL) induced mild larval malformations, only at highest concentrations, while altering juvenile body size, siphon morphology and heart rate. Despite limited toxicity, both nanofibers and VEN elicited distinct, concentration-dependent behavioral phenotypes. In larvae, VEN reorganized activity states and spatial exploration, while CNF and TOCNF altered swimming behavior states, with TOCNF additionally affecting kinematics. Mixtures induced multidimensional behavioral profiles, distinct from those elicited by single compounds and non-additive mixture effects were observed. Changes in mantle and siphon contraction dynamics were also detected in adults, with compound- and body-region-specific effects persisting after transfer in clean seawater. Our findings establish quantitative behavior as a sensitive complement to conventional developmental endpoints,for assessing the effects of nanofibers and pharmaceuticals, and identify *Ciona* as a valuable chordate model for evaluating the sub-lethal and mixture effects of emerging marine contaminants.

## INTRODUCTION

Sublethal responses, particularly behavioral endpoints, are increasingly recognized as sensitive and innovative tools in ecotoxicology^1,2^. Among them, locomotor responses provide rapid and sensitive tools to detect sublethal effects in marine organisms and can complement classical phenotypic evaluations. In recent years, quantitative behavioral analysis has become a progressively effective approach for studying how nervous system functions translate into measurable motor responses^3,4^. Behavior is no longer considered merely a descriptive endpoint, but rather a complex and highly informative measure that can be decomposed into postural dynamics, locomotor patterns, and transitions between behavioral states^5,6^. This is particularly relevant for ecotoxicological studies, in which fine-scale functional alterations may occur even in the absence of obvious morphological defects^1,2^. Contaminants of emerging concern (CECs) comprise a diverse group of pollutants whose increasing detection in the environment has raised concern because of their potential impacts on ecosystems and human health^7^. Among these, pharmaceuticals and nanofibers are of particular interest because they can affect both the developmental and functional outcomes of marine organisms^8–10^. Antidepressants are bioactive compounds designed to modulate monoaminergic neurotransmission, a neurochemical pathway that is broadly conserved across animal taxa^11^, and have raised particular environmental concern because of their extensive global use, which further increased during and after the COVID-19 pandemic^12^. Among them, venlafaxine (VEN), a serotonin-norepinephrine reuptake inhibitor (SNRI), is a drug prescribed for the treatment of major depression and generalized anxiety disorders^13^. VEN is one of the most frequently detected contaminants in marine coastal waters, with the highest concentration of 291 ng/L^14^. VEN has been associated with developmental, neurofunctional and behavioral alterations in *in vivo* studies with aquatic ecotoxicological models, either invertebrates (*Daphnia magna, Mytilus galloprovincialis)* and fish (*Danio rerio*)^9,15–17^.

Fibers are among the most widespread contaminants in the global marine environment^18^, and their presence has increased further in recent years, partly due to the widespread use and improper disposal of medical masks during the COVID-19 pandemic^19^. Notably, cellulose-based fibers, mostly associated with textiles, represent a substantial fraction of fibers found in surface marine waters (accounting for 79.5%) in a global survey^18^. Once released into the environment, these fibers can undergo mechanical degradation, leading to their fragmentation into smaller micro- and nanoscale fragments^20,21^, commonly classified as nanocellulose based materials, (NCMs). These have attracted considerable attention due to their renewable origin, high specific surface area, mechanical strength, and versatile physicochemical properties^22^. These characteristics have promoted their development for a wide range of applications, including as reinforcing and functional additives in packaging^23^, components of cosmetic formulations^24^, and as building blocks of sorbent materials for water treatment^25^. The expanding production and use of these materials raise concerns regarding their release into aquatic environments during manufacture, use, and disposal, ultimately leading to their accumulation in coastal marine ecosystems. Data on the environmental release and concentrations of NCMs remain unavailable, partly due to the widespread natural occurrence of cellulose, which makes it particularly challenging to distinguish anthropogenic NCMs from naturally occurring cellulose in environmental matrices^26^. Furthermore, their environmental fate and ecotoxicological effects remain poorly understood when referring to marine organisms^27^. NCMs may further interact with co-occurring contaminants due to their high surface area and adsorptive properties, potentially modifying contaminant dispersion, bioavailability and toxicity^25,28,29^.

Our previous findings provided the first evidence that cellulose nanofibers can be uptaken by embryos of the marine mussel *Mytilus galloprovincialis*, without inducing detectable embryotoxic effects while VEN has effects on larval development. Under combined exposure, no significant additional effects were detected^9^. However, the absence of additional embryotoxicity does not exclude potential interactions between the two contaminants that may become apparent when more sensitive endpoints are considered. In this context, a more detailed assessment of sublethal responses, particularly behavioral alterations, could provide further insights into the effects of combined exposure. Investigating these responses in marine model organisms with well-established behavioral endpoints may therefore help elucidate the potential impacts of co-exposure^30,31^. The ascidian *Ciona spp.* (like *Ciona robusta* and *Ciona intestinalis*) are increasingly recognized as valuable marine chordate models in ecotoxicology^32,33^, owing to their sessile filter-feeding adult stage, rapid embryonic development, and close phylogenetic relationship with vertebrates^34,35^. Their life cycle provides multiple experimentally relevant windows of sensitivity: the non-feeding, swimming larva is suitable for assessing early developmental and morphological alterations, while metamorphosis and juvenile development allow the evaluation of settlement, post-metamorphic growth, and early organ formation^36–38^. However, morphological assessment alone cannot fully describe contaminant effects, as functional alterations may occur even without evident structural defects. In *C. intestinalis*, quantitative behavioral analysis has recently been applied to selected stages of the life cycle: larval swimming has been decomposed into postural metrics, locomotor patterns, and behavioral state transitions^30^, while in adults markerless pose estimation revealed a rich repertoire of spontaneous and stimulus-evoked postural dynamics, organized into distinct behavioral states and stereotyped modules^31^. Despite recent advances in quantitative behavioral phenotyping and its application to pharmacological perturbations in *Ciona intestinalis* larvae, these approaches have yet to be broadly adopted in ecotoxicological investigations, particularly for assessing the effects of emerging contaminants and contaminant mixture.

In this study, we addressed this knowledge gap by integrating morphological and behavioral assessments to evaluate the effects of VEN, and two chemically distinct cellulose nanofibers (CNFs), alone and in combination, across different life stages of *Ciona*. Both CNFs are characterized by a diameter of 20–50 nm and a length of 1-5 µm. More specifically we used non-oxidized cellulose nanofibers (CNF)^39^, produced by enzymatic pretreatment, and TEMPO-oxidized cellulose nanofibers (TOCNF)^40^ obtained by oxidation mediated by the 2,2,6,6-Tetramethylpiperidine 1-oxyl (TEMPO)/NaCLO/KBr system^10^. This latter approach introduces carboxylic groups on the nanofibers surface, providing fibers with a surface much more negatively charged than that of CNF^10^. Using different approaches, we aimed to shed light on the single and combined effects of these contaminants by testing concentrations representative of both environmental levels and hotspot scenarios. This allowed us to evaluate not only phenotypic effects, but mainly behavioral changes that may reveal functional alterations not detectable through morphological assessment alone and predictive of long-term outcomes.

## RESULTS

### Single and combined exposure to CNF, TOCNF and VEN does not induce embryotoxic effects

To assess developmental toxicity, embryos of *C. intestinalis* and *C. robusta* were exposed from the 2-cell stage up to the larval stage to CNF or TOCNF (0.01–10 µg/mL) and VEN (0.1–5 µg/mL in *C. intestinalis*; 0.1–1 µg/mL in *C. robusta*).

Neither CNF nor TOCNF significantly affected the proportion of normally developed larvae in either species (Supplementary Figs. S1A′–A‴, S1B–C; S3A–B and Supplementary Data 1-4). VEN produced similar limited effects, with a significant increase in mild malformations only at the highest concentration tested in both species (5 µg/mL in *C. intestinalis* and 1 µg/mL in *C. robusta*; Fig. 1A–C; Supplementary Fig. S3C and Supplementary Data 5-7).

**Figure 1.**
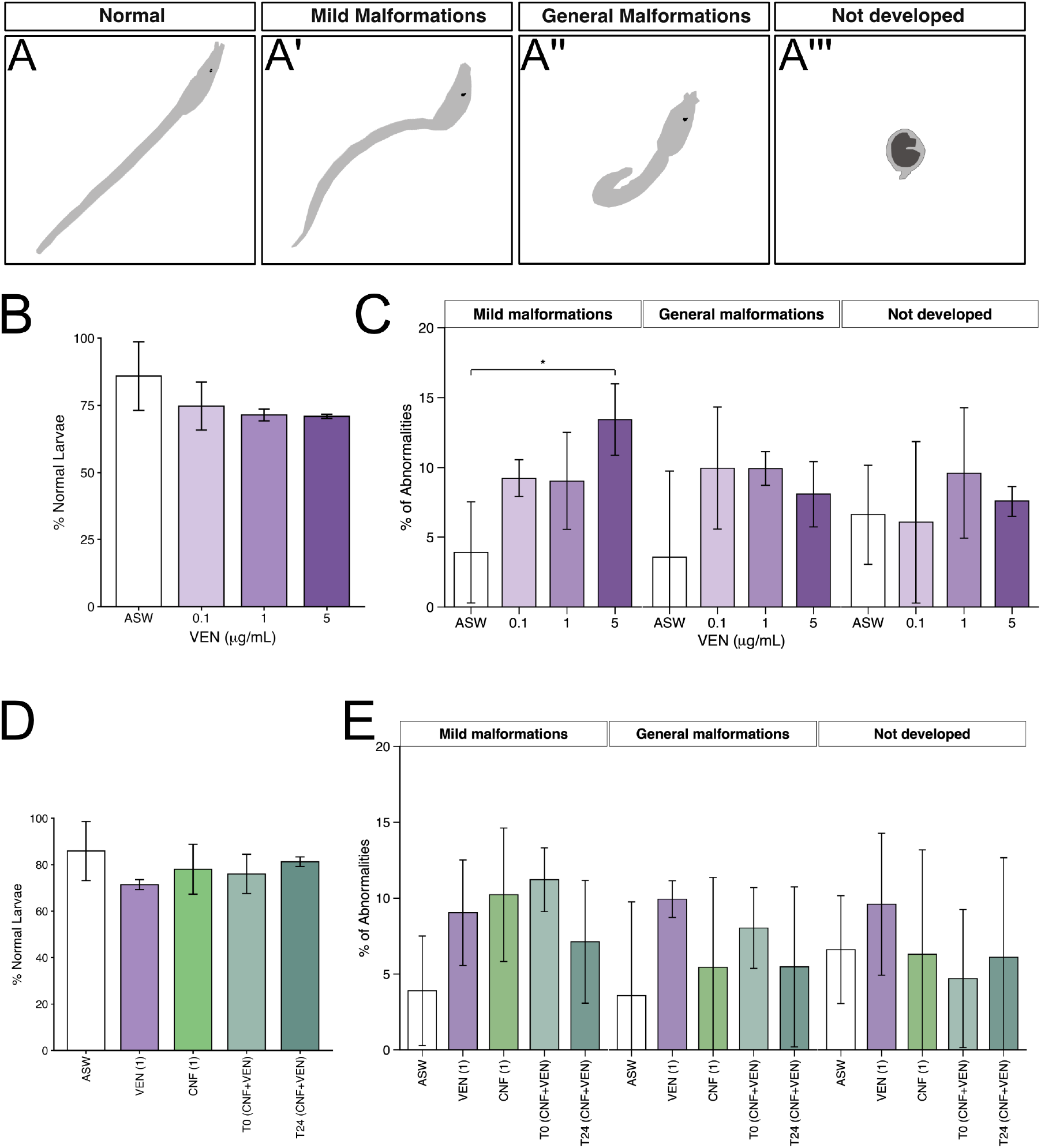
Effect of VEN, CNF and CNF+VEN on *Ciona intestinalis embryo development*. (A-A’’’) Representative schematic illustrations of larval developmental phenotypes observed in *Ciona intestinalis*. (B) The percentage (%) of normal larvae exposed to VEN and to ASW as control. (C) The percentage (%) of individuals exhibiting mild malformations, general malformations, or developmental arrest following exposure to VEN. (D-E) Percentage (%) of normal larvae (D) or individuals exhibiting mild malformations, general malformations, or developmental arrest (E) following exposure to VEN, CNF, and CNF+VEN, without or with 24 h preincubation (T0, T24). Data are expressed as mean ± SD. Statistical analysis was performed using the Kruskal–Wallis test followed by Dunn’s post hoc multiple-comparison test. Statistical significance was set at p < 0.05. *p < 0.05.

To examine mixture effects, embryos were co-exposed to CNF + VEN or TOCNF + VEN under two conditions: immediate exposure to freshly prepared mixtures (T0) or exposure following 24 h of mixture preincubation (T24). In *C. intestinalis*, neither mixture significantly affected the proportion of normal larvae or the incidence of developmental abnormalities with T0 mixture (Fig. 1D–E; Supplementary Fig. S2 and Supplementary Data 8-9). Following T24 preincubation, both mixtures showed a modest reduction in the proportion of larvae displaying mild malformations, while TOCNF + VEN also showed a reduction in general malformations. However, none of these differences reached statistical significance, providing no evidence of a protective effect of mixture preincubation on embryonic development (Fig. 1D–E; Supplementary Fig. S2 and Supplementary Data 8-9). Comparable results were obtained in *C. robusta*, with mixture not producing substantial changes in developmental toxicity relative to the responses observed in *C. intestinalis* (Supplementary Fig. S3D–E and Supplementary Data 10-11). Overall, CNF and TOCNF showed no embryotoxicity under the tested conditions, while VEN induced mild developmental abnormalities only at the highest concentrations. Combined exposure did not produce detectable changes in larvae development, regardless of mixture preincubation, indicating that the tested contaminant combinations did not significantly modify embryo-larval development in either species.

### CNF, TOCNF, and venlafaxine differentially reorganize larval behavioral states and swimming trajectories

To determine how CNF and VEN influence larval behavior, we exposed *Ciona* larvae to CNF, TOCNF, and VEN at 0.1 or 1 µg/mL in ASW using ASW alone as control. Swimming behavior was classified into three previously defined states^30^: roaming, characterized by sustained active swimming; dwelling, characterized by more localized movement; and quiescence, during which little or no movement occurred. At the lower concentration of 0.1 µg/mL, CNF, TOCNF and VEN produced no statistically significant change in the measured behavioral-state parameters compared to controls (Fig. 2A and and Supplementary Data 12). Trajectory analysis nevertheless identified selective low-concentration effects. CNF reduced both mean tortuosity (BH-adjusted p = 0.0256) and winding (BH-adjusted p = 0.0472). VEN similarly reduced mean tortuosity (BH-adjusted p = 0.0234) and winding (-adjusted p = 0.0234). For the 90^th^-percentile summaries shown in Fig. 2, CNF and VEN effects on tortuosity and winding were significant (Fig. 2I-J and Supplementary Data 13-14), whereas TOCNF did not differ significantly from control for the analyzed low-dose trajectory measures. The trajectory measurements further showed that each treatment affected a different aspect of movement geometry. TOCNF reduced path curvature relative to the control, whereas CNF and VEN reduced tortuosity, a measure of how indirect or convoluted a trajectory is (Fig. 2E,F). CNF and VEN also reduced winding, which captures the cumulative turning of the swimming path (Fig. 2G). Together, these results suggest that low-concentration CNF and VEN produced straighter, less rotational trajectories, despite their different effects on behavioral-state dynamics.

**Figure 2.**
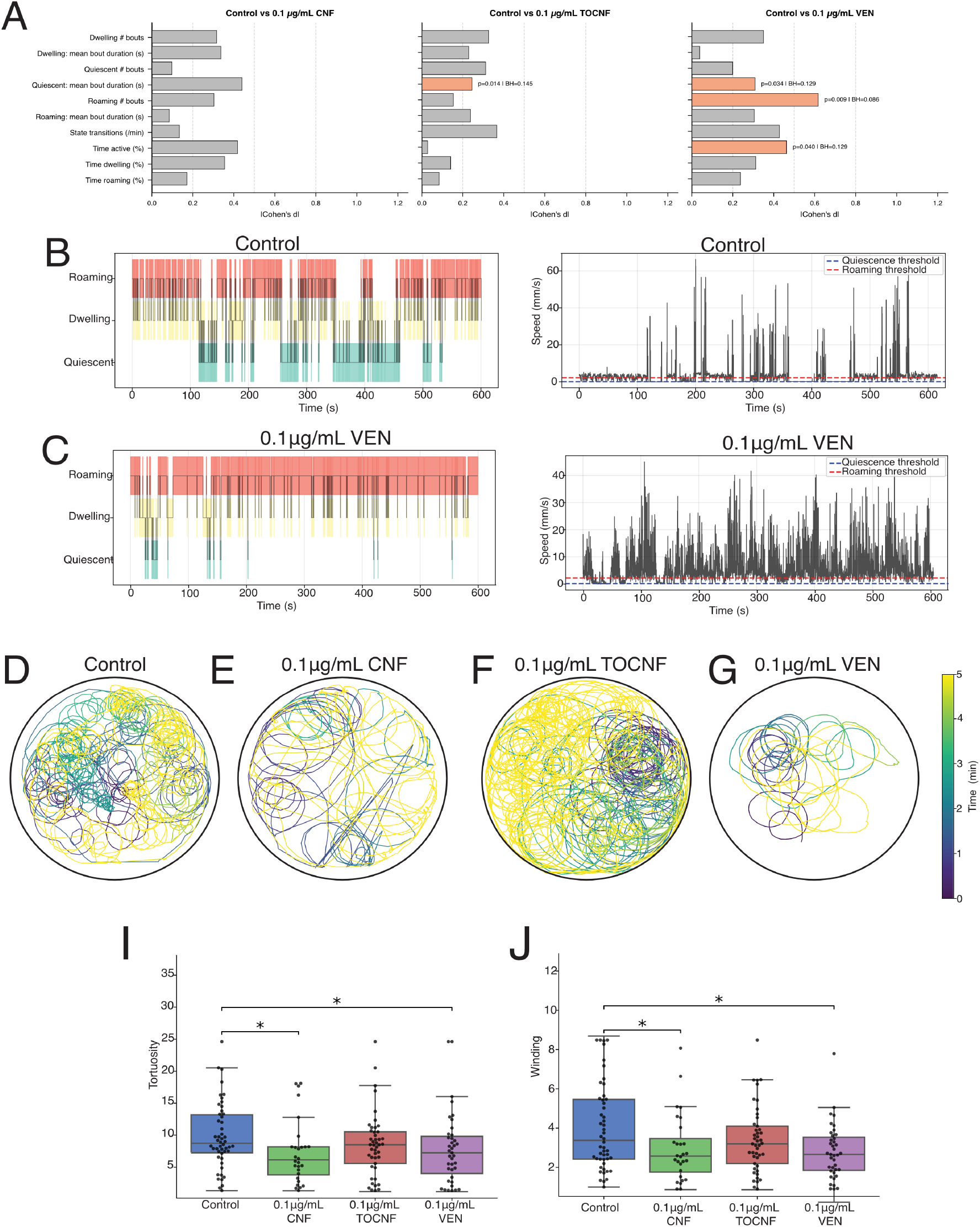
Effects of CNF, TOCNF and VEN at 0.1 µg/mL on locomotor behavior and movement patterns. (A) Effect size analysis (Cohen’s *d*) comparing control organisms (only in ASW) with those exposed to 0.1 µg/mL CNF, TOCNF, or VEN across the analyzed behavioral parameters. Orange bars indicate comparisons with significant unadjusted *p*-values (*p* < 0.05) that did not remain significant after Benjamini–Hochberg (BH) correction.(B–C) Representative behavioral-state sequences and speed profiles over time for control organisms (B) and organisms exposed to 0.1 µg/mL VEN (C),(D–G) Representative movement trajectories for control (D), CNF- (E), TOCNF- (F), and VEN-exposed organisms (G), with trajectory color indicating recording time. (I–J) Distribution of tortuosity (I) and winding (J) in control and exposed groups. Pairwise comparisons between each treatment group and the control were performed using two-sided Mann–Whitney U tests. Statistical significance was set at p ≤ 0.05. *p < 0.05.

At 1 µg/mL, CNF did not differ significantly from control for any behavioral-state metric after BH correction (all adjusted p ≥ 0.0578; Fig. 3A and Fig. S4 and Supplementary Data 15). Raw differences in roaming-bout number and percentage roaming therefore did not survive correction and are not treated as statistically supported effects.

**Figure 3.**
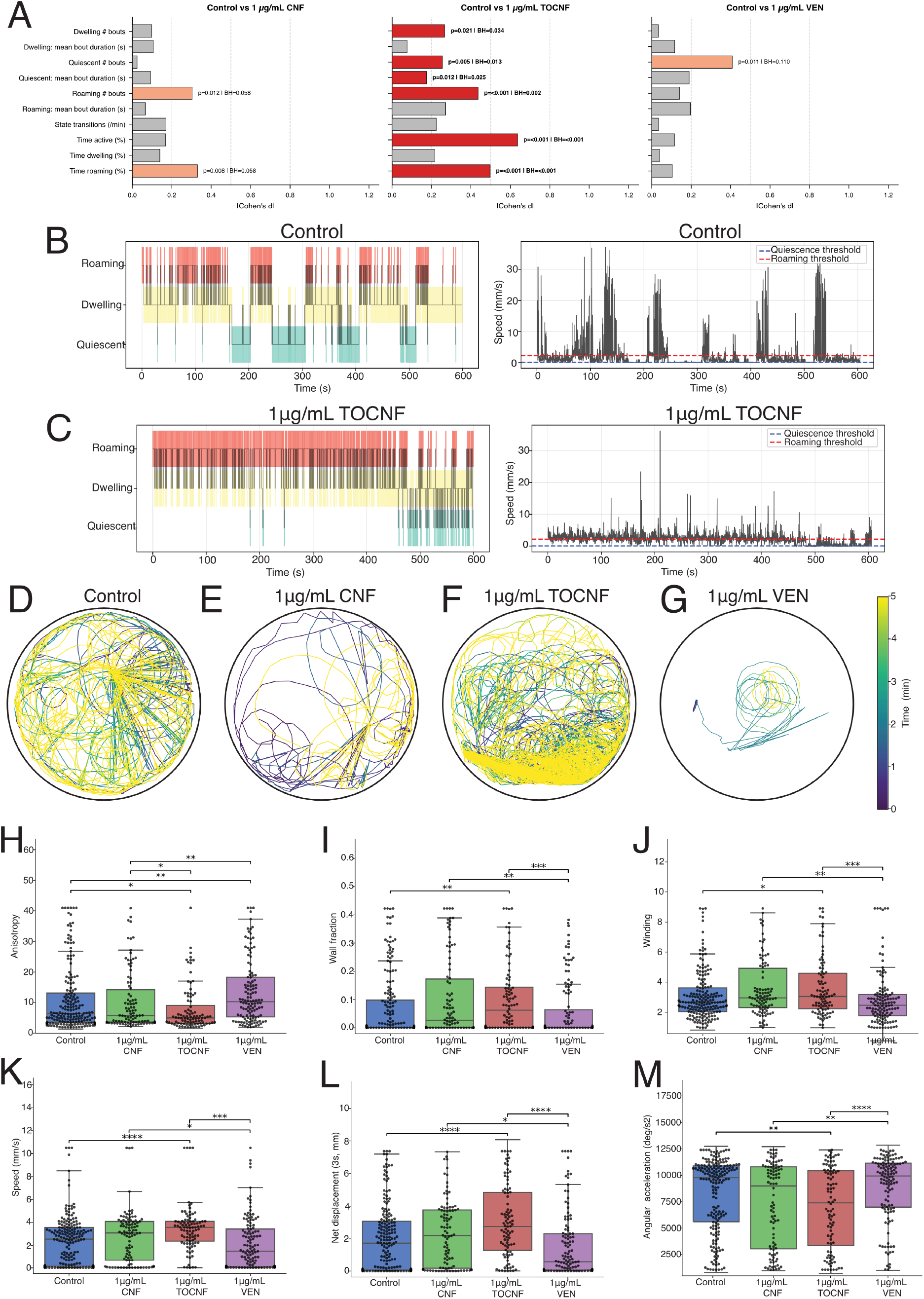
Effects of CNF, TOCNF, and VEN at 1 µg/mL on locomotor behavior and movement patterns. (A) Effect size analysis (Cohen’s *d*) comparing control organisms (exposed to ASW only) with those exposed toCNF, TOCNF, or VEN across behavioral-state and activity-related parameters. Orange bars indicate comparisons with significant unadjusted *p*-values (*p* < 0.05) that did not remain significant after Benjamini–Hochberg (BH) correction, whereas red bars indicate comparisons that remained significant after BH correction (BH-adjusted *p* < 0.05). (B–C) Representative behavioral-state sequences and speed profiles over time for control organisms (B) and organisms exposed to TOCNF (C), (D–G) Representative movement trajectories for control (D), CNF-(E), TOCNF-(F), and VEN-exposed organisms (G), with trajectory color indicating recording time. (H–M) Distribution of anisotropy (H), wall fraction (I), winding (J), speed (K), net displacement (L), and angular acceleration (M) across experimental groups. Pairwise comparisons among experimental groups were performed using two-sided Mann–Whitney U tests. Statistical significance was set at *p* ≤ 0.05. *p < 0.05, **p < 0.01, ***p < 0.001, ****p < 0.0001.

TOCNF produced the clearest state-level reorganization, but its direction was toward greater rather than reduced activity. Relative to control, TOCNF increased dwelling bouts (BH-adjusted p = 0.0344) and roaming bouts (BH-adjusted p = 0.0024), while reducing quiescent-bout number (BH-adjusted p = 0.0133) and mean quiescent-bout duration (BH-adjusted p = 0.0249). Accordingly, time active and time roaming increased (BH-adjusted p = 1.62 × 10⁻⁵ and BH-adjusted p = 3.91 × 10⁻⁴ respectively) (Supplementary Data 15). VEN produced no corrected state-level differences from control. Kinematic and arena measures reinforced the distinct TOCNF phenotype. Compared with control, TOCNF reduced anisotropy (BH-adjusted p = 0.027) and angular acceleration (adjusted p = 0.0098, d = −0.373), while increasing wall fraction (0.074 ± 0.133 to 0.108 ± 0.145; adjusted p = 0.0017), winding (adjusted p = 0.0293), speed p90 (adjusted p = 5.13 × 10⁻⁵) and 3-s net-displacement p90 (adjusted p = 1.01 × 10⁻⁴). VEN increased anisotropy (adjusted p = 0.0101) but did not differ from control for the other five plotted measures. No CNF–control comparison survived correction (Fig. 3H-M and Supplementary Data 16).

Direct treatment-to-treatment comparisons further distinguished the fiber responses. CNF and TOCNF did not differ significantly after correction, whereas both differed broadly from VEN. All six plotted variables differed between TOCNF and VEN after BH correction, with TOCNF showing lower anisotropy and angular acceleration but higher wall association, winding, speed and net displacement (all adjusted p ≤ 7.53 × 10⁻⁴). CNF also differed from VEN for all six variables (adjusted p ≤ 0.0302) (Fig. 3H-M and Supplementary Data 16-17). Collectively, the corrected analyses indicate that the dominant 1 µg/mL response was a TOCNF-associated increase in active-state expression and locomotor displacement, while VEN selectively altered directional arena use.

### Combined exposure reveals non-additive effects of cellulose nanofibers and venlafaxine on larval behavior

To test mixture effects, larvae co-exposed to CNF + VEN or TOCNF + VEN (1 µg/mL each) were compared directly with each corresponding single-compound group (in ASW). Representative trajectories and state sequences illustrate distinct temporal and spatial patterns (Supplementary Fig. S5 and Supplementary Data 18), and inferential conclusions were based on BH-adjusted feature and principal-component comparisons.

CNF + VEN showed limited feature-level separation from CNF alone, as none of the 33 tested features remained significant after BH correction (Fig. 4A and Supplementary Data 19). Relative to VEN alone, however, the mixture showed greater 3-s net displacement p90 (BH-adjusted *p* = 0.0412). In PCA space, CNF + VEN differed from VEN on PC1 (BH-adjusted *p* = 0.0402), but not from CNF on any retained component. Consistent with these results, the mixture centroid was displaced from VEN primarily along PC1, while remaining closer to CNF across the PC1–PC2 and PC3–PC4 projections (Fig. 4B-D and Supplementary Data 19-20). TOCNF + VEN produced a more distinct response. Relative to TOCNF alone, the mixture reduced winding p90 (BH-adjusted *p* = 0.0042), increased quiescent time (BH-adjusted *p* = 0.0459), and consequently reduced active time (BH-adjusted *p* = 0.0459) (Fig. 4A and Supplementary Data 19). The mixture also differed from TOCNF on PC4 (BH-adjusted *p* = 0.0007). Relative to VEN alone, TOCNF + VEN increased 3-s net displacement p90 (BH-adjusted *p* = 0.0346), radius of gyration p90 (BH-adjusted *p* = 0.0063), wall fraction p90 (BH-adjusted *p* = 0.0012), and median roaming-bout duration (BH-adjusted *p* = 0.0346), and also differed on PC4 (BH-adjusted *p* = 0.0007). In the PCA projections, the mixture occupied an intermediate or distinct position relative to the individual compounds along PC1–PC2, with the clearest separation occurring along PC4 (Fig. 4E–F Supplementary Data 19-20). These results indicate that TOCNF + VEN generated a multivariate behavioral profile that was not explained by either single-compound exposure alone.

**Figure 4.**
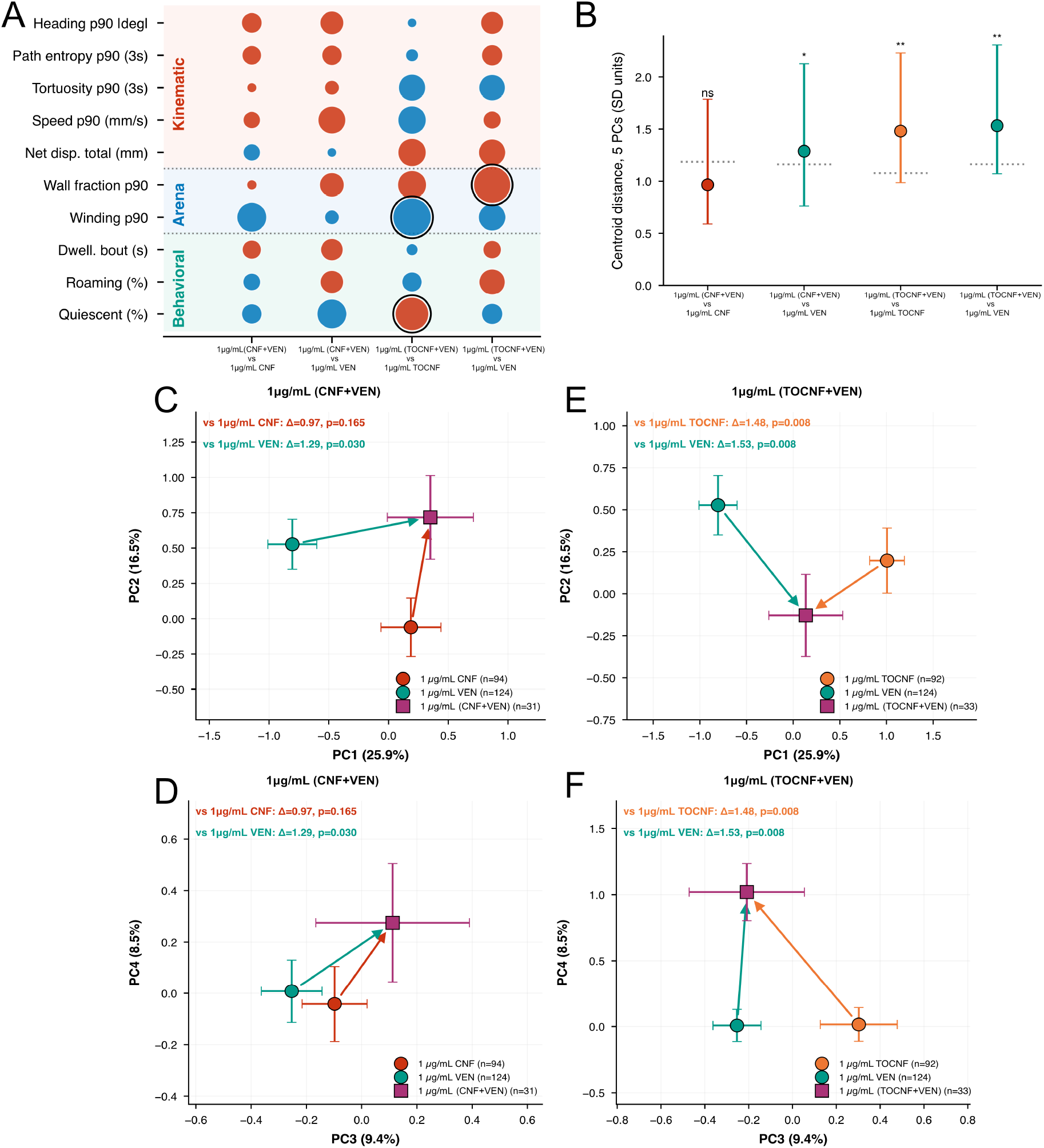
Effects of combined exposure to CNF or TOCNF with VEN on locomotor behavior and multivariate behavioral profiles. (A) Effect-size analysis comparing combined exposure to CNF + VEN or TOCNF + VEN with the corresponding single-compound exposures. The bubble plot summarizes ten locomotor parameters grouped into three functional domains: behavioral (quiescence, roaming, and dwelling-bout duration), arena exploration (winding p90 and wall fraction p90), and kinematic (total net displacement, speed p90, tortuosity p90, path entropy p90, and heading p90). Red and blue bubbles indicate increases and decreases, respectively, relative to the corresponding single-compound exposure. Bubble size reflects the absolute effect-size magnitude (|d|), while black outlines indicate statistically significant differences after Benjamini–Hochberg correction (BH-adjusted p < 0.05). (B) Magnitude of multivariate behavioral differences between combined and single-compound exposures, expressed as centroid distances in the five-dimensional principal component space (PC1–PC5). Points represent centroid distances, with error bars indicating the associated uncertainty. Statistical significance is indicated above each comparison (ns, not significant; *p < 0.05; **p < 0.01). (C–D) PCA of locomotor behavioral profiles following exposure to CNF, VEN, and CNF + VEN at 1 µg/mL. Panels show the distribution of group centroids along PC1 and PC2 (C) and PC3 and PC4 (D). Points represent group centroids, with horizontal and vertical error bars indicating variability along each principal component. Arrows illustrate shifts in multivariate behavioral profiles from the individual exposures toward the combined exposure. Pairwise comparisons between combined and single-compound exposures are reported as centroid distances (Δ) and associated p-values. (E–F) Corresponding PCA projections for TOCNF, VEN, and TOCNF + VEN at 1 µg/mL, showing group centroids along PC1 and PC2 (E) and PC3 and PC4 (F). Points, error bars, and arrows are represented as described for panels C–D, highlighting changes in multivariate behavioral profiles associated with combined exposure. Centroid distances (Δ) and corresponding p-values indicate the magnitude and statistical significance of differences between combined and individual exposures.

### VEN, but not CNF or TOCNF, drives post-metamorphic morphological effects following single and combined exposures

To investigate whether CNF, TOCNF, and VEN affect post-metamorphic development, *C. intestinalis* and *C. robusta* were exposed to each contaminant at concentrations of 0.1 and 1 µg/mL. In *C. intestinalis*, exposure started at the 3b juvenile stage and continued until the stage 4, whereas in *C. robusta*, animals were exposed from the larval stage through juvenile development. Morphological examination revealed that VEN affected juvenile development in both species, reducing the proportion of normally developed individuals and increasing the occurrence of two main phenotypes: reduced body size and an abnormal oral siphon (Fig. 5A–C; Supplementary Fig. S7A–B and Supplementary Data 21-23). These alterations were significant at 1 µg/mL in both species (p < 0.05), indicating that post-metamorphic development is sensitive to VEN exposure. To determine whether these morphological changes were accompanied by physiological alterations, we measured cardiac activity in exposed juveniles. VEN significantly reduced heart rate in both species, although the response differed in sensitivity. In *C. intestinalis*, a significant decrease was detected at 1 µg/mL compared with the control (p < 0.01; Fig. 5D and Supplementary Data 24). In *C. robusta*, heart rate was already significantly reduced at 0.1 µg/mL (p < 0.01), with a more pronounced decrease at 1 µg/mL (p < 0.0001). The difference between the two concentrations was also significant (p < 0.0001; Supplementary Fig. S7B and Supplementary Data 25). These findings indicate that VEN exposure affected both morphological development and cardiac function during the juvenile stage. In contrast, exposure to CNF or TOCNF alone did not produce detectable morphological alterations in either species at the concentrations tested (Figs. 5E–F and S7C–D and Supplementary Data 26-29).

**Figure 5.**
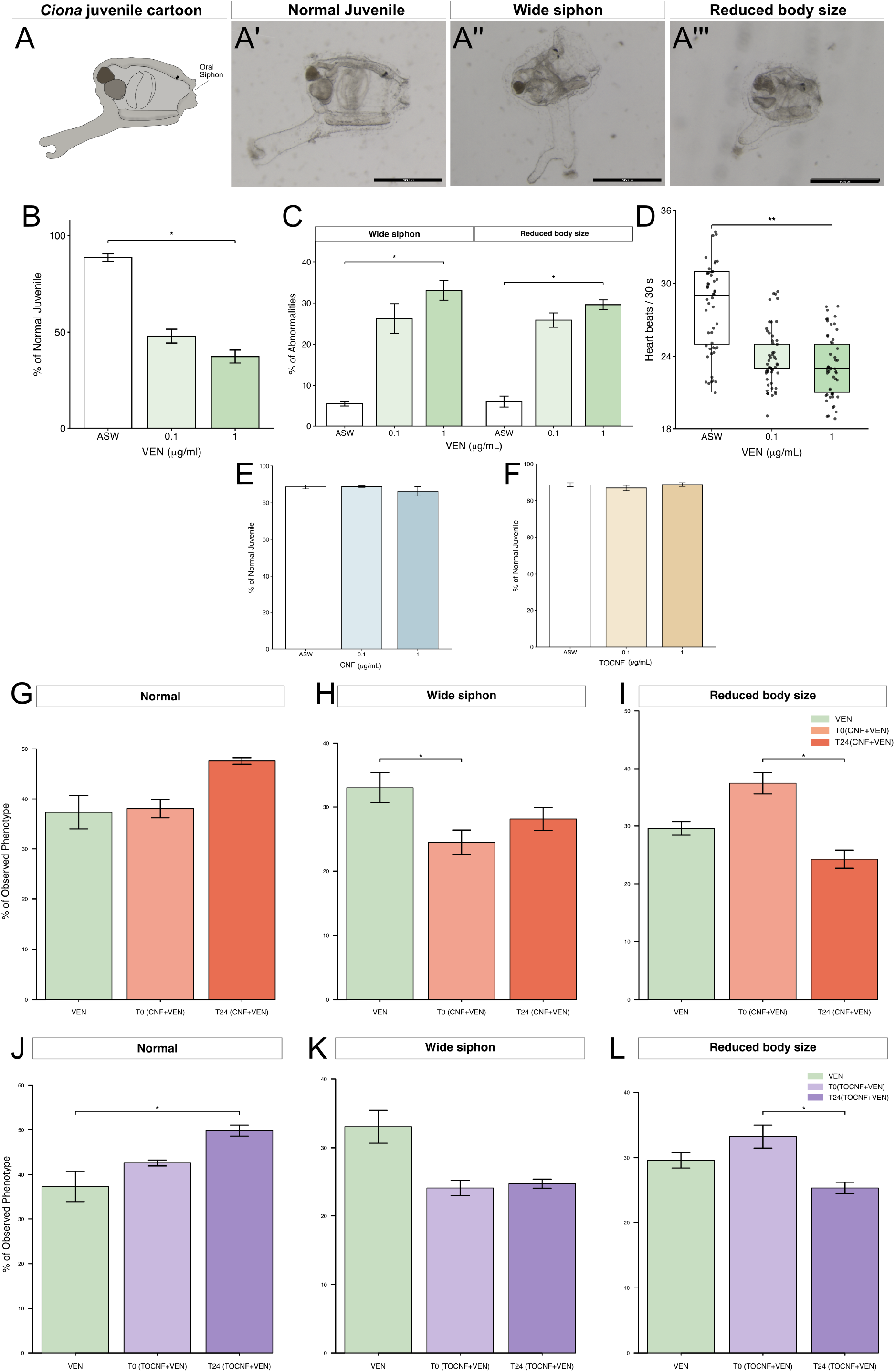
Effect of CNF, TOCNF and VEN on *C. intestinalis* juvenile development. (A) Schematic illustration of a *Ciona* juvenile, highlighting the oral siphon(A’–A″) Representative images of a normal juvenile (A’) wide siphon (A′’) and reduced body size (A″’). (B) Percentage (%) of normal juveniles following exposure to VEN. (C) Percentage (%) of juveniles exhibiting wide siphon or reduced body size following exposure to VEN. (D) Heart rate in juveniles exposed to VEN. (E–F) Percentage (%) of normal juveniles following exposure to CNF (E) or TOCNF (F). (G–L) Comparison of juveniles exposed to VEN alone with those exposed to CNF+VEN (G-I) or TOCNF+VEN (J-L), without or after 24 h preincubation (T0 T24). Bars represent mean ± SD, while heart rate data (D) are presented as boxplots with individual observations. Statistical analysis was performed using the Kruskal–Wallis test followed by Dunn’s post hoc multiple-comparison test. Statistical significance was set at p < 0.05. *p < 0.05, **p < 0.01.. Scale bar = 343.5 µm.

To investigate fiber uptake, juveniles of *C. robusta* at the stage 4, when juveniles start to filter, were exposed for 24 h to rhodamine B-labelled CNF or TOCNF at 0.1 and 1 µg/mL. Fluorescence was detected within exposed juveniles at both concentrations, providing evidence of internalization of both fiber types despite the absence of morphological abnormalities (Supplementary Fig. S9).

We next examined whether combined exposure to VEN and CNF or TOCNF modified juvenile development compared with the corresponding single-compound treatments. In *C. intestinalis*, the effects varied according to mixture preparation. Compared with VEN alone, exposure to mixtures preincubated for 24 h (T24) was associated with a higher proportion of normal juveniles and a lower incidence of wide oral siphons. Juveniles displaying reduced body size were generally more frequent following immediate exposure to freshly prepared mixtures (T0) than following T24 exposure, suggesting that mixture preincubation may influence the developmental response (Fig. 5G–L and Supplementary Data 30-31). In *C. robusta*, the proportion of normally developed juveniles remained close to zero following combined exposure, regardless of mixture preincubation. Wide oral siphons and reduced body size were the predominant phenotypes under both T0 and T24 conditions (Supplementary Fig. S7E–H and Supplementary Data 32-33). A comparison of the combination treatments with CNF or TOCNF alone revealed, in both species, a decrease in the percentage of normal juveniles and an increase in morphological abnormalities, both at T0 and at T24 (Figs. S6A-F and S8A-F and Supplementary Data 34-37). Overall, the developmental effects of combined exposure were largely comparable to those induced by VEN alone, indicating that VEN, rather than CNF or TOCNF, was the main contributor to the observed juvenile abnormalities, consistent with results from single exposure. Nevertheless, the differences in phenotype distribution observed between T0 and T24 exposure, particularly the lower incidence of reduced body size following T24 incubation, compared to T0, suggest that contaminant interactions can produce less severe developmental defects (Fig. 5; Supplementary Figure S8).

### CNF, TOCNF, and venlafaxine produce distinct acute and persistent effects on adult behavior

To automatically track body posture and contraction dynamics in adult *C. intestinalis* specimens, we employed the DeepLabCut model described in ^31^. Representative frames before and after pose estimation are shown in Figures 6B and 6C. The analysis quantified overall activity together with the amplitude, duration, contraction speed, and inter-pulse interval of movements involving the mantle, atrial siphon, and oral siphon (Figure 6D).

**Figure 6.**
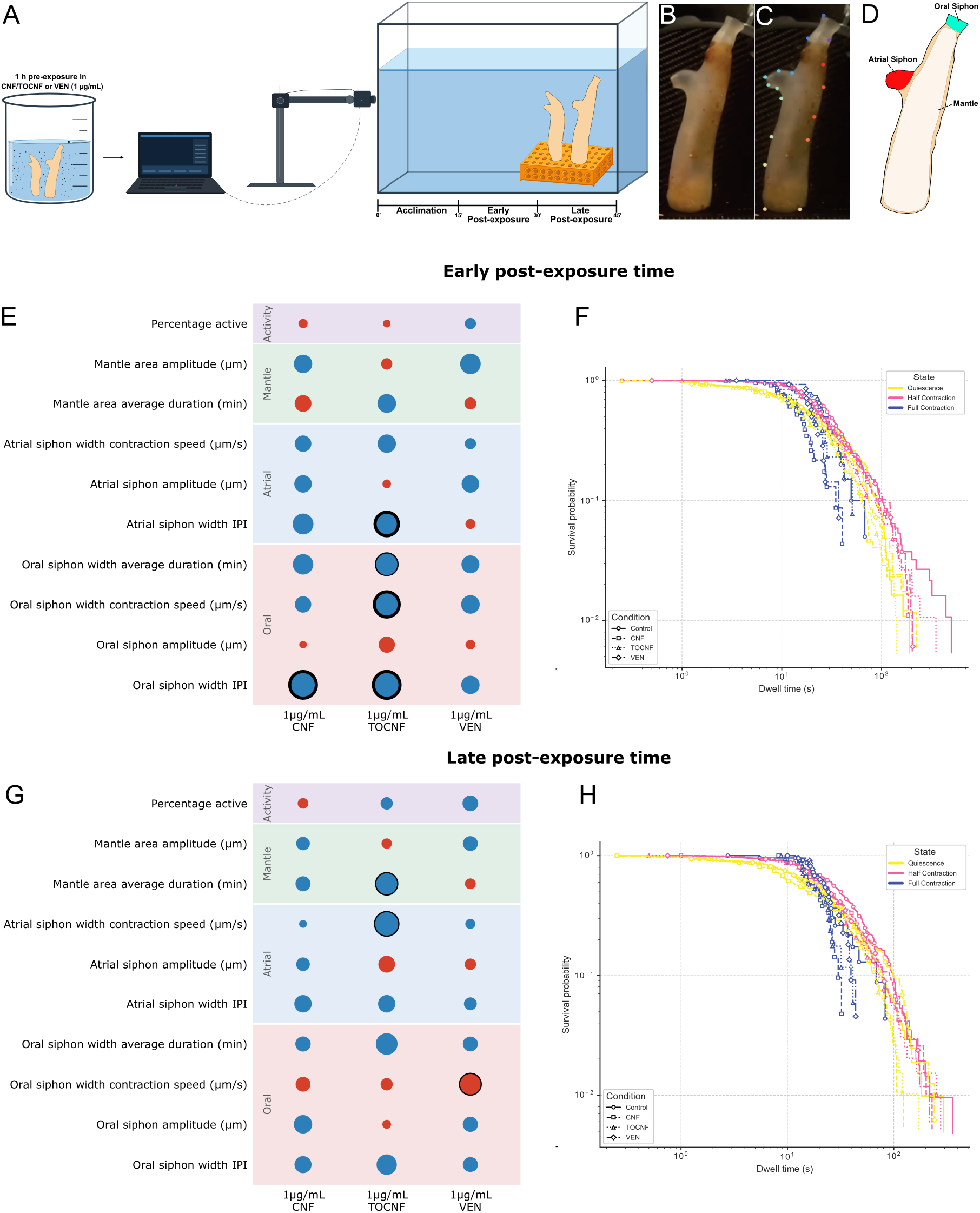
Experimental setup, behavioral analysis, and contraction-state responses of *C. intestinalis* adults following exposure to CNF, TOCNF, and VEN. (A) Schematic representation of the experimental setup and exposure protocol. (B–C) Representative video frames of an adult *C. intestinalis* before (B) and after (C) image analysis, showing the tracking points used to quantify behavioral and contraction-related parameters. (D) Schematic illustration of an adult *C. intestinalis* highlighting the anatomical regions analyzed: mantle, atrial siphon, and oral siphon. (E) Bubble plot summarizing changes in activity and mantle, atrial siphon, and oral siphon parameters during the early post-exposure period following exposure to CNF, TOCNF, or VEN at 1 µg/mL. The analyzed parameters include the percentage of active adults, mantle area amplitude and average duration, atrial siphon contraction speed, amplitude and inter-peak interval (IPI), and oral siphon average duration, contraction speed, amplitude and IPI. Bubble size represents the absolute effect size (|Cohen’s d|, treatment − control), and colour indicates its direction (red, higher than control; blue, lower than control). Contraction speed is signed (negative values denote contraction), so blue indicates faster contraction. Thick black rims mark BH-adjusted p < 0.05 and thin black rims mark uncorrected p < 0.05 only (two-sided Mann–Whitney U test; BH correction within each treatment and period, across 21 contraction and 3 state features). Control n = 18; CNF, TOCNF and VEN n = 14 each. Additional significant features are shown in Fig. S10. (F) Dwell-time survival curves during the early post-exposure period. (G) Bubble plot summarizing changes in the same activity and contraction-related parameters during the late post-exposure period following exposure to CNF, TOCNF, or VEN at 1 µg/mL. As in panel E, red and blue bubbles indicate increases and decreases relative to the control, respectively, while bubble size represents the magnitude of the observed change. (H) Dwell-time survival curves during the late post-exposure period, showing the probability of remaining in quiescence, half-contraction, or full-contraction states over time in control adults and adults pre-exposed to contaminants. In panels F and H, colors identify the behavioral states, while different symbols distinguish the control and the different contaminant treatments.

To examine effects in adult *Ciona*, animals were exposed separately to CNF, TOCNF or VEN at 1 µg/mL for 60 min, transferred to untreated seawater (NFSW) and recorded during consecutive early and late 15-min post-exposure periods (Fig. 6A–D). Corrected comparisons were performed separately for contraction features, unified-state features and per-animal median state dwell times. During the early period, CNF selectively altered three contraction features after BH correction (Fig. 6E; Fig. S10A–C). Oral-siphon contraction rate increased from 0.411 ± 0.168 to 0.629 ± 0.223 events min⁻¹ (adjusted p = 0.046), oral-siphon mean inter-pulse interval decreased from 2.581 ± 1.046 to 1.567 ± 0.503 min (adjusted p = 0.034), and atrial-siphon mean contraction duration decreased from 0.937 ± 0.410 to 0.499 ± 0.113 min (adjusted p = 0.00518). Other apparent CNF-associated differences did not survive correction.

TOCNF produced a broader early response (Fig. 6E; Supplementary Fig. S10 and Supplementary Data 38-39). Oral-siphon contraction rate increased (0.411 ± 0.168 to 0.662 ± 0.202 events min⁻¹; adjusted p = 0.0122), mean inter-pulse interval decreased (2.581 ± 1.046 to 1.556 ± 0.477 min; adjusted p = 0.0122), and contraction speed became faster (−9.920 ± 4.648 to −15.654 ± 6.316 µm/s; adjusted p = 0.0275). Atrial-siphon contraction rate increased (0.500 ± 0.204 to 0.700 ± 0.250 events/min; adjusted p = 0.046), mean inter-pulse interval decreased (2.142 ± 0.806 to 1.510 ± 0.499 min; adjusted p = 0.0404), IPI variability increased (0.484 ± 0.184 to 0.642 ± 0.153; adjusted p = 0.0311), and contraction duration decreased (0.937 ± 0.410 to 0.573 ± 0.209 min; adjusted p = 0.0256). VEN did not alter any of the 21 contraction features after BH correction during the early period (Fig. 6E and Supplementary Data 38-39).

During the late post-exposure period, no contraction feature remained significant after correction for CNF, TOCNF or VEN (Fig. 6G and Supplementary Data 38-39). Several TOCNF comparisons had large effect sizes and raw (p<0.05), including shorter mantle and atrial durations and faster atrial contraction/relaxation, but their adjusted p-values were 0.0543 and therefore did not meet the prespecified significance threshold. Similarly, VEN-exposed animals showed slower oral-siphon contraction that was nominally significant only (raw p = 0.022). Likewise, no treatment altered percentage active, full-contraction time or half-contraction time in either period after correction (Fig. 6E,G). Per-animal median dwell times for quiescence, half contraction and full contraction also showed no BH-significant treatment effects in either recording period. In the late period, shorter half-contraction dwell times after TOCNF and VEN exposure were nominally significant before correction (p = 0.0304 and 0.0334) but not afterward (adjusted p = 0.0911 and 0.100, respectively) (Fig. 6H,F Supplementary Data 40). Dwell-time survival curves provided a complementary visualization of the persistence of quiescent, half-contraction, and full-contraction states during the early and late post-exposure periods (Fig. 6F,H). Across treatments, full-contraction bouts were generally shorter, whereas half-contraction and quiescent states showed longer dwell times. However, the substantial overlap between control and exposure curves, together with the absence of BH-significant differences in per-animal median dwell times, provided no statistically supported evidence that CNF, TOCNF, or VEN altered state persistence. The greater overlap observed during the late period was consistent with the absence of corrected late post-exposure effects.

Overall, the statistically supported adult response was acute and structure-specific, comprising early changes in oral- and atrial-siphon contraction timing following CNF and, more prominently, TOCNF exposure. No treatment produced statistically supported changes in contraction features or state persistence during the late post-exposure period.

## DISCUSSION

In this study, we characterized the acute and sub-lethal effects of CNF, TOCNF, and VEN, tested individually or in combination, in *C. intestinalis* and *C. robusta* across various stages of their life cycle. We assessed the effects on embryo-larval and juvenile development along with behavioral changes in the larvae and adults of only *C. intestinalis*. This integrated approach allowed us to compare morphological and behavioral endpoints, highlighting varying sensitivity depending on the developmental stage and the type of contaminant.

In our experiments, CNFs caused no developmental abnormalities in both species at the tested concentrations (0.01-10 µg/mL for embryos and 0.1-1 µg/mL for juveniles) indicating relatively low acute toxicity. The few contributions on CNFs ecotoxicity available up to now vary upon exposure concentration, physicochemical properties, and the sensitivity of biological models^41,42^. Developmental abnormalities were reported in sea urchins’ embryos of *Arbacia lixula* and *Paracentrotus lividus*, upon TOCNF exposure only at very high concentrations (100 and 1000 µg/mL)^8^ unlikely to be present in marine coastal waters^43^. Similarly, our previous findings on mussel embryos showed an increase in developmental alterations (e.g. curling larvae) at 10 µg/mL, upon acute exposure, and reduced shell size in 7 days^9^. This suggests that the effects of CNFs on development of marine organisms may be detected primarily at relatively high exposure levels, while lower concentrations may not produce easily detectable morphological changes.

Regarding VEN, studies in aquatic species have shown its potential to affect early developmental stages^9,17,44,45^. In zebrafish, developmental inhibition and sub-lethal effects, including premature hatching and reduced heart rate, were reported at relatively high concentrations (100–230 μg/mL)^45^. In our previous study on *M. galloprovincialis* a significant reduction in the percentage of D-larvae starting at 0.1 µg/mL was reported, while at the highest concentration tested (1 µg/mL), VEN also induced a significant reduction in larval shell size and impaired shell formation^9^. In the present study, VEN exposure also induced measurable effects during *Ciona* larval development, with an increase in the incidence of mild malformations detected at the highest concentrations tested (1-5 µg/mL).

However, such findings cannot rule out the possibility of sublethal functional changes. Behavioral-state and kinematic/arena analyses in fact revealed distinct concentration- and contaminant-dependent responses, capturing complementary effects on activity allocation, swimming dynamics, and spatial organization.

Although At 0.1 µg/mL, VEN did not produce significant changes in behavioral-state parameters after BH correction, descriptive differences were observed in the temporal distribution of activity mostly interpreted as trends rather than evidence of behavioral-state reorganization. Significant effects at this concentration were instead restricted to trajectory geometry, with VEN reducing tortuosity and winding, consistent with straighter and less rotational swimming paths. At 1 µg/mL, VEN likewise did not produce behavioral-state differences, while increased anisotropy, indicating a more directional pattern of arena use was observed. Thus, within the concentration range tested, the statistically supported effects of VEN were selective and primarily related to the spatial organization of swimming rather than to the allocation of time among roaming, dwelling, and quiescent states.

In *Ciona*, monoaminergic signaling plays a central role in organizing locomotor states and transitions between active and inactive behaviors, with serotonin and norepinephrine contributing to the modulation of exploratory swimming ^30^. Because VEN alters serotonergic and noradrenergic neurotransmission, changes in the frequency and persistence of locomotor states may provide a particularly sensitive indication of its neurobehavioral effects. Similar non-monotonic responses have also been reported in zebrafish larvae, where low VEN concentrations increased locomotor activity whereas higher concentrations produced weaker or opposing effects ^46^. Other antidepressant classes have been reported to alter spontaneous swimming and behavioral-state organization in *Ciona* larvae, supporting the sensitivity of larval locomotor profiling to neuroactive contaminants^30,47^.

Together with the present findings, these observations indicate that high-resolution locomotor analyses, including trajectory geometry and arena-use metrics, can detect selective effects of neuroactive contaminants that may not be evident from conventional developmental endpoints.

Concerning nanofibers, while no behavioral-state differences after BH correction were observed upon CNF exposure at 1 µg/mL, TOCNF increased active and roaming time, roaming and dwelling bouts, and reduced the number and duration of quiescent bouts. TOCNF also increased speed, net displacement, winding, and wall association while reducing anisotropy and angular acceleration. Thus, TOCNF produced the strongest single-compound larval phenotype, characterized by increased active-state expression and locomotor displacement.

The stronger larval behavioral alterations observed following TOCNF exposure highlight the importance of physicochemical properties of the two CNF, along with their behavior in sea water suspensions, in shaping biological outcomes as already described^10^. As previously observed, TOCNF remains largely intact compared to CNF upon sonication in ASW^10^, could represent a mechanical obstacle toward *Ciona* body affecting swimming performance and behavior.

In addition to this, TEMPO-mediated oxidation introduces carboxyl groups onto the cellulose backbone, resulting in a negative surface charge compared with non-oxidized CNF. Considering that the larval cuticle (the outermost layer of the tunic) is coated with glycosaminoglycans, containing negatively charged functional groups ^48,49^, electrostatic repulsion between these negatively charged components of the larval tunic and the anionic surface of TOCNF may contribute to interfering with normal larval swimming behavior potentially accounting for the observed increase in kinematic activity. Although increased locomotor activity cannot be directly interpreted as adverse, sustained elevations in swimming effort could increase energetic expenditure, potentially affecting growth, settlement success, or survival under natural environmental conditions.

Considering that sensitivity to contaminants may change across ontogeny, we also evaluated the effects of the selected contaminants at the juvenile stage. Exposure to CNF and TOCNF at 0.1 and 1 µg/mL did not result in any morphological alterations in either species. On the other hand, C. *robusta* juveniles can internalize both rhodamine-labelled CNF and TOCNF consistent with previous findings showing their uptake in bivalve mollusks *M. galloprovincialis* ^9,10^.

In contrast juveniles appeared to be more sensitive to VEN exposure, with a reduced body size and oral siphon abnormalities observed at 1 µg/mL. VEN injection (1 and 10 ng/embryo) into zebrafish embryos at the 1–4-cell stage has also been shown to impair juvenile growth, resulting in reduced body mass and length up to 60 dpf^50^.

The sensitivity observed in *Ciona* juveniles may be associated with the profound morphological and physiological changes that characterize post-metamorphic development. During this phase, the development and functional maturation of various organs are completed, including the heart, whose contractile activity does not appear until metamorphosis is completed ^51,52^. Particularly notable was the reduction in heart rate observed in juveniles, at 1 µg/mL in *C. intestinalis* and even present at 0.1 µg/mL in *C. robusta.* This different sensitivity could likely be due to the different time points at which exposure began in the two species.

VEN-induced alterations in cardiac function have been already reported in zebrafish, with a decrease in heart rate observed at 72 and 96 hpf following exposure to the highest tested concentration of VEN (10ng/embryo)^53^.

Behavioral responses upon VEN and CNFs exposure on *Ciona* adults, allowed us to reliably monitor and quantify response to contaminant exposure. The post-exposure responses indicate that CNF, TOCNF, and VEN did not cause a uniform increase or decrease in adult activity. Instead, each treatment altered a different combination of mantle, oral-siphon, and atrial-siphon measurements. The mixed response profiles indicate a reorganization of motor coordination rather than generalized hypoactivity or hyperactivity. In adults of *Ciona*, the oral and atrial siphons are extensively innervated by distinct anterior and posterior nerve branches that originate from the cerebral ganglion^54^. Sensory stimulation of the siphons can elicit coordinated withdrawal responses whose integrity depends on connections with the central nervous system, indicating that siphon behavior integrates peripheral sensory information with centrally mediated motor output^55,56^. Mantle and siphon kinematics therefore provide sensitive integrative endpoints for detecting contaminant-induced functional alterations. Adult *Ciona* displays structured contraction states whose temporal organization can be quantified using markerless tracking^31^. In the present study, however, the substantial overlap among dwell-time curves and the absence of BH-significant per-animal differences provided no evidence that exposure altered state persistence.

Combined exposure introduces an additional level of complexity because interactions between contaminants may alter the magnitude or nature of the responses observed following single-compound exposure. Although evidence concerning mixtures of CECs is still limited, CNMs have been shown to interact with pharmaceutical contaminants, potentially influencing their environmental fate ^57^. Depending on the properties of the materials and compounds involved, these interactions may enhance, attenuate, or qualitatively modify toxicity^58^. In our previous study, combined exposure to VEN and CNF or TOCNF in embryos of bivalve mollusk *M. galloprovincialis* resulted in a slight reduction (not statistically significant) in malformed larvae upon mixture exposure^9^.

During the assessment of combined effects on *Ciona* larval development, neither the VEN/CNF combination nor the VEN/TOCNF combination caused a clear enhancement in developmental toxicity compared to contaminants alone, regardless of whether the components were combined immediately or preincubated for 24 hours. If anything, the T24 treatments showed a trend toward fewer mild abnormalities, but this effect was not statistically significant and therefore does not support the hypothesis of a protective effect at this stage of development. The absence of developmental abnormalities did not, however, preclude alterations at the behavioral level that could, in turn, influence subsequent developmental stages. Combined exposure to CNF–VEN or TOCNF–VEN produced distinct swimming phenotypes relative to the corresponding single-compound treatments.

Mixture exposure produced behavioral profiles that differed from those of the corresponding single compounds. CNF + VEN differed only modestly from its components, whereas TOCNF + VEN showed broader changes in state allocation, movement geometry, and PCA space. Because neither nanofiber consistently enhanced or suppressed VEN effects, the results support mixture-specific, non-additive responses but do not establish synergy or antagonism. It could be hypothesized that differences in the chemical structure of the two nanofibers may influence their interaction with VEN resulting in distinct behavioral profiles, both in the comparison with the individual treatments.

Analyzing juveniles’ morphology, however, we showed that the preincubated mixtures (T24) increased the percentage of normal juveniles compared to VEN alone reducing mainly VEN-associated reduced body size phenotype. The differences between T0 and T24 suggest that preincubation of contaminants before exposure can influence their biological effects.

One possible explanation is that VEN gradually adsorbs on the surface of CNFs during the 24-hour preincubation period, reducing the fraction of the VEN freely available. TOCNF exhibits substantially higher affinity for cationic pharmaceuticals than unmodified CNFs, primarily due to the negatively charged carboxylate groups introduced by TEMPO oxidation ^59^. This finding is particularly relevant to VEN, which predominantly exists in its protonated form under environmentally relevant pH conditions favouring electrostatic interactions with negatively charged adsorbent surfaces ^60^. Together, these findings suggest that electrostatic interactions may contribute to VEN adsorption onto TOCNF surfaces. Further investigation on the nature of such interactions however are needed before such a hypothesis can be supported.

## CONCLUSIONS

Our study demonstrates that quantitative behavioral profiling is a sensitive approach for identifying the sublethal effects of emerging contaminants such as VEN and CNF that might go undetected in conventional morphological assessments. By integrating developmental, physiological, and behavioral parameters across the different life stages of *Ciona spp.*, we demonstrate that CNF, TOCNF and VEN elicit distinct, concentration-dependent responses that go beyond obvious developmental toxicity. Although CNF and TOCNF induced only limited morphological alterations, they significantly altered the swimming dynamics of larvae and the contractile behavior of adults, highlighting the sensitivity of behavioral organization in *Ciona* upon exposure. In contrast, VEN affected both behavioral activity and post-metamorphic development, including the growth of juveniles, siphon morphology, and cardiac activity. It is important to note that combined exposure to CNF/TOCNF and VEN produced distinct behavioral profiles that could not be easily predicted based on the effects of single exposure, while preincubation of the nanofibers with VEN partially attenuated developmental abnormalities in juveniles. These results suggest that interactions between contaminants and the physicochemical properties along with behavior of the CNF/TOCNF in seawater media may influence biological responses in a life-stage-dependent manner. Overall, our results confirm *Ciona* as a valuable marine chordate model for studying the functional consequences of emerging contaminants and demonstrate the importance of integrating high-resolution behavioral responses into ecotoxicological assessments to capture subtle and complex effects that traditional toxicity endpoints might overlook.

## MATERIALS AND METHODS

### Reagents and equipment

All reagents used for the synthesis of CNF and TOCNF are described in the supplementary materials. Venlafaxine hydrochloride (VEN), obtained from a prescription drug formulation, was initially dissolved in Milli-Q water to prepare stock solutions at concentrations of 1 and 0.1 mg/mL. These stock solutions were subsequently diluted in the exposure medium to obtain final VEN concentrations of 1 and 0.1 μg/mL. Exposure media consisted of artificial seawater (ASW) for *C. intestinalis* and natural filtered seawater (NFSW) for *C. robusta*.

### Synthesis and characterization of CNF and TOCNF in in MilliQ, ASW and NFSW

Both CNF and TOCNF, including the rodhamine-labeled ones, were synthesized following a procedure previously described^10^, with additional details provided in the Supplementary Material. Briefly, CNF were produced by endoglucanase enzymatic treatment of an aqueous cellulose suspension, followed by filtration, resuspension, mechanical homogenization, and finally freeze-drying, to remove water while preventing hornification, resulting in a white powder. TOCNF were prepared via a well-known TEMPO-mediated oxidation of cellulose by means of an aqueous NaClO/KBr solution. TEMPO-oxidized cellulose was precipitated by acidification, filtered, re-suspended and ultrasonicated to promote the separation of single TOCNF. The resulting product was freeze-dryed, yielding a pale yellowish powder. The carboxyl group content of TOCNF was determined by colorimetric titration using phenolphthalein as an indicator, as previously described^10,61^. The behavior of CNF and TOCNF in both seawater media as ASW for *C. intestinalis* and NFSW for *C. robusta* were useful for understanding their potential bio-interactions upon suspension during exposure^10^.

### Organism tested

*Adults specimens of C. intestinalis* were collected at Døsjevika, Bildøy Marina AS, Bergen, Norway (postcode 5353; GPS coordinates: 60.344330, 5.110812). *C. intestinalis* adults were maintained in a dedicated aquaculture facility at 10 °C and pH 8.2 under constant illumination. Fertilisation and embryonic development were performed according to established protocols^30,62^. Larvae were obtained from independent fertilisation events and reared at 14 °C until 36 hours post-fertilization (hpf). Juveniles were similarly derived from independent fertilisations and maintained at 14 °C until reaching developmental stage 4^37^.

Adult *C. robusta* were collected from the Gulf of Taranto (Italy) by local fishermen and transported to the aquarium facility of the Stazione Zoologica Anton Dohrn (Naples, Italy). Animals were acclimated for 3-5 days and subsequently maintained under controlled laboratory conditions as previously described^33^. Larvae were obtained from independent fertilisation events and reared at 18 °C until 18 hpf. Juveniles were likewise generated from independent fertilizations and maintained at 18 °C until reaching developmental stage 4.

### Embryotoxicity

Fertilized embryos at the two-cell stage were exposed to individual contaminants or contaminant mixtures (CNF + VEN and TOCNF + VEN). For *C. intestinalis*, exposures were conducted in artificial seawater (ASW; Red Sea Salt, pH 8.4, salinity 3.3-3.4%, maintained at 14 °C) as previously described^63^. For *C. robusta*, exposures were performed in natural filtered seawater (NFSW; Gulf of Naples, filtered through a 0.20 μm membrane, salinity 40‰, pH 7.95) as described^33^.

For single-fiber assays, CNF and TOCNF suspensions were prepared at 100 μg/mL in 50 mL of the corresponding seawater medium and dispersed by sonication as described^10^. Stock suspensions were subsequently diluted in the exposure medium (ASW for *C. intestinalis* and NFSW for *C. robusta*) to obtain final concentrations ranging from 0.01 to 10 μg/mL. VEN stock solutions were diluted in the corresponding exposure medium to achieve final concentrations of 0.1, 1, and 5 μg/mL for *C. intestinalis* and 0.1 and 1 μg/mL for *C. robusta*. Combined exposures were performed under two experimental conditions: immediate exposure (T0) and exposure following a 24 h pre-incubation period (T24). For T24 treatments, CNF or TOCNF and VEN were mixed and incubated for 24 h under gentle agitation before embryo exposure. All treatments were applied continuously from the two-cell stage until larval development. Embryotoxicity assays were conducted by transferring embryos at the two-cell stage into 6-well plates containing 5 mL of treatment solution. Embryos were exposed to seawater controls, CNF or TOCNF (0.01-10 μg/mL), VEN (*C. intestinalis*: 0.1 and 1 μg/mL; *C. robusta*: 0.1 and 1 μg/mL), or their corresponding mixtures (1 μg/mL). Treatment effects were assessed at the larval stage by light microscopy. Endpoints included the percentage of normally developed and hatched larvae, as well as the incidence of morphological abnormalities relative to controls. Normal larvae exhibited typical morphology, including correct trunk and palp formation and complete tail elongation. Abnormal phenotypes were classified into three categories following the Tunicate Anatomical and Developmental Ontology ^33,64^: mild malformations, general malformations, and non-developed embryos. Mild malformations were characterized by a shortened trunk with an otherwise normally developed tail. General malformations included more severe developmental defects, such as a shortened, kinked, or disorganized tail accompanied by abnormal trunk morphology. Embryos classified as non-developed had arrested development before reaching the larval stage. All experiments were performed with three biological replicates per treatment, each consisting of embryos derived from independent fertilisation events.

### Larval and post-metamorphic exposure

For *C. intestinalis*, exposure experiments were initiated in early juveniles at the late 3b stage and continued until the stage 4. In *C. robusta*, exposure began at the larval stage and continued through metamorphosis until stage 4, as defined by^37^. CNF, TOCNF, and VEN were tested individually and in combination. Treatment solutions were prepared using the same procedures described for the embryotoxicity assays. Exposures were conducted in the corresponding control seawater medium (ASW for *C. intestinalis* and NFSW for *C. robusta*) containing CNF, TOCNF, or VEN at final concentrations of 0.1 or 1 μg/mL. Mixtures of CNF+VEN and TOCNF+VEN were tested at a final concentration of 1 μg/mL at both T0 and T24. Exposure media were renewed every 48 h throughout the experiment. All treatments were performed using three biological replicates, each consisting of juveniles derived from independent fertilisation events. At stage 4, juvenile phenotypes were evaluated under a stereomicroscope and classified as normal, reduced body size, or wide siphon. Juveniles classified as reduced body size exhibited an overall decrease in body size relative to controls while retaining the characteristic post-metamorphic body plan. Wide siphon juveniles were characterized by an abnormally enlarged siphon opening that was disproportionate to body size. Cardiac activity was also assessed in each treatment group. Heartbeats were counted manually for 30 s in *C. intestinalis* juveniles and for 60 s in *C. robusta* juveniles. Morphological endpoints were expressed as the percentage of juveniles in each phenotypic category, while heartbeat frequency was analysed as an indicator of physiological performance.

### Larval experimental design for behavioral analyses

*C.intestinalis* larvae were exposed to CNF or TOCNF and VEN in ASW at concentrations of 0.1 and 1 μg/mL. Binary mixtures were tested using both contaminants at 1 μg/mL.

For single-fiber treatments, larvae were directly exposed to either CNF or TOCNF. For VEN treatments, larvae were pre-exposed to the antidepressant for 30 min before behavioral recording. In combined treatments, larvae were first pre-exposed to VEN for 30 min and subsequently exposed to the corresponding CNF + VEN or TOCNF + VEN mixture (Fig. S11).

Following treatment, larvae were transferred to the recording arena and allowed to acclimate for 5 min. behavior was then recorded for an additional 10 min, and this period was used for all behavioral analyses.

### Adult experimental design for behavioral analyses

Adults of *C. intestinalis* were exposed to CNF, TOCNF, and VEN in ASW at a concentration of 1 μg/mL. Prior to behavioral recordings, animals were pre-exposed to the respective treatment for 1 h in 1 L beakers, with two individuals maintained per beaker. Following the pre-exposure period, animals were transferred to a 54-L tank (60 × 30 cm) containing filtered seawater (NFSW) supplemented with 5 mL of an algal mixture prepared from stock cultures (1.4 mL of *Chaetoceros calcitrans*, 1.4 mL of *Rhinomonas*, 1.4 mL of *Isochrysis* sp., and 700 μL of *Synechococcus* sp.), where they were allowed to acclimate for 15 min. Behavior was then recorded during a 15-min phase referred to as the early post-exposure period, followed by an additional 15-min observation phase referred to as the late post-exposure period. All recording phases were conducted under undisturbed conditions. Both recording periods were used for the behavioral analyses.

### Video recording and pose estimation

#### Larvae

Individual larvae (one per arena) were recorded between 2-8 hph (hours post-hatching) ^62^ for 15 minutes at 30 frames per second using a DMK 33UP1300 camera (Imaging Source) coupled to an MVL75M1 lens and an additional 2 C-mount extensions CML10 and CML25 (Thorlabs). The larvae were placed in circular arenas (0.8% agarose in ASW), with a diameter of 10 mm and a depth of 3 mm^30^. The final 10 minutes of each recording were retained for analysis to allow behavioral acclimatisation. Larval posture was tracked using DeepLabCut^65^. The skeleton comprised 49 landmarks spanning the head, trunk, and tail, providing a spatially resolved representation of body shape and orientation at each frame.

#### Adult

Individual adult specimens were recorded for 30 min, comprising two consecutive 15 min recording periods, at a frame rate of 20 frames s⁻¹. Video recordings were analyzed using the DeepLabCut multi-animal pose estimation framework. The anatomical skeleton consisted of 21 landmarks positioned on key body structures, including the oral siphon (dorsal and ventral margins and siphonal collar), the atrial siphon (dorsal and ventral margins and siphonal collar), and a distributed set of landmarks along the mantle. These landmark coordinates were used to generate morphometric time series describing body-wall dynamics and behavioral activity.

To reduce computational demands while preserving the temporal resolution of contraction events, recordings were downsampled by a factor of five, resulting in an effective sampling frequency of 4 Hz. This resolution was sufficient to capture contraction dynamics, which typically occur over timescales of several seconds to tens of seconds.

### Statistical analysis

For the phenotypic characterization, data were expressed as mean ± standard deviation (SD), the nonparametric Kruskal–Wallis test was applied, followed by Dunn’s *post hoc* test for multiple comparisons, which do not require a normality assumption. For the behavioral experiments, the unit of replication was the individual animal. Each treatment group was compared with its concentration-matched control (larvae) or exposure-matched control (adults; early and late post-exposure recordings analyzed separately) using two-sided Mann-Whitney U tests, which do not require normality assumptions. P-values were adjusted using the Benjamini-Hochberg false discovery rate procedure. Each correction family comprised all features tested within one comparison (one compound at one concentration or exposure period), and was formed separately for behavioral-state features and for kinematic/arena features (larvae) or contraction features (adults). Features that are arithmetic complements of other tested features (% quiescent = 100 − % active; adult quiescence fraction = 1 − duty cycle; event count ∝ contraction rate) were excluded from the correction families.Dwell-time distributions of adult behavioral states are shown as survival curves pooled across bouts. For statistical comparison, each animal’s median dwell time per state was compared with the exposure-matched control (Mann-Whitney U, BH correction across the three states within each comparison), avoiding pseudoreplication from treating bouts of the same animal as independent.

Detailed statistical results are reported in the tables provided in the Supplementary Materials.

Statistical significance was set at p < 0.05, and levels of significance were indicated as follows: *p < 0.05, **p < 0.01, ***p < 0.001, ****p < 0.0001. Phenotypic characterization was analyzed in R; all behavioral analyses were performed in Python (see Software).

### Principal component analysis and behavioral space

PCA was used to represent the multivariate behavioral response in a reduced-dimensional behavioral space. Before PCA, right-skewed features were log-transformed: for larvae, these were speed, acceleration, angular velocity and acceleration, net displacement, radius of gyration, bout durations and transition rate; for adults, they were event count, contraction rate, duration, amplitude and contraction/relaxation speeds. Features were then standardized to zero mean and unit variance. Features with a coefficient of variation below 0.05 were removed. Redundancy was then reduced with a two-step, category-aware Spearman correlation filter. Within each feature category (larvae: kinematic, arena, behavioral state; adults: oral siphon, atrial siphon, mantle, activity), features correlated at |ρ| ≥ 0.75 with an already-selected feature were removed, using greedy selection ordered by decreasing variance with predefined priority features (e.g. % time in state) considered first. Across categories, features were removed at |ρ| ≥ 0.92, while a minimum number of features per category was retained. These steps reduced the candidate set from [33] to 10 features for larvae and from [28] to 10 for adults. The number of principal components was chosen by the Kaiser criterion (eigenvalue > 1, constrained to 2–7), giving 5 components for larvae and 6 for adults. For display (loading plots, bubble plots, box plots), the 10 features with the largest absolute loading on any retained component were selected, with at least one descriptor of each behavioral state. For larvae, the feature filters and the PCA were fitted on all animals of the single-compound concentration series (0.1 and 1 μg/mL, including controls), so that controls defined the reference region of the behavioral space. Animals from the combination experiment were projected into this space using the same scaling and loadings without refitting, allowing single-compound and combination effects to be compared on identical axes. For adults, the space was fitted on the late post-exposure recording, and early post-exposure animals were projected into it in the same way.The first two principal components, PC1–PC2, and the third and fourth principal components, PC3–PC4, are presented separately. Each group is shown using individual animal scores, a 95% confidence ellipse based on the covariance matrix and the chi-squared distribution with two degrees of freedom, and a group centroid calculated as the mean PC score. To compare combinations with their components, each combination was compared directly with each component compound alone at the matching concentration. In PCA space, group centroids are shown ± SEM. The shift between groups was quantified as the Euclidean distance between centroids across all retained components, with a 95% bootstrap confidence interval (2,000 resamples) and a permutation test (5,000 label permutations; BH-corrected across comparisons). Per-component and per-feature differences are reported as Cohen’s d with Mann-Whitney U tests (BH-corrected within each comparison).

### Software

Pose estimation was performed with DeepLabCut (v2.9). All behavioral analyses were performed in Python 3.11.14 on Linux. Data processing and statistical analysis used NumPy 2.3.5, pandas 2.3.3, SciPy 1.16.3 (signal filtering, peak detection, Mann–Whitney U, Wilcoxon signed-rank and Fisher’s exact tests), scikit-learn 1.7.2 (standardisation and principal component analysis), statsmodels 0.14.5 (seasonal decomposition and Benjamini–Hochberg correction) and tslearn 0.7.0 (time-series z-score normalisation). Polygon areas were computed with Shapely 2.1.2. Figures were produced with Matplotlib 3.10.8 and seaborn 0.13.2. Phenotypic data were analyzed in GraphPad Prism 8.0.1 (GraphPad Software, San Diego, CA, USA).

All analysis code is available at: https://github.com/ChatzigeorgiouGroup/Ecotox_behavior_ciona_larvae_adult

## RESOURCE AVAILABILITY

### Lead contact

Further information and requests for resources and reagents should be directed to and will be fulfilled by the lead contact, M. Chatzigeorgiou and F. Ristoratore

### Materials availability

This study did not generate any new materials.

### Data and code availability

Raw video data will be deposited in Zenodo upon publication.

## ACKNOWLEDGEMENTS

Antonio Morgillo has been supported by a PhD fellowship co-funded by the Stazione Zoologica Anton Dohrn and “PhD program in Environmental, Geological and Polar Sciences and Technologies” (XXXIX° cycle) of the University of Siena. C.P acknowledges the RETURN Extended Partnership and received funding from the European Union Next-GenerationEU (National Recovery and Resilience Plan – NRRP, Mission 4, Component 2, Investment 1.3 – D.D. 1243 2/8/2022, PE0000005). M.C. acknowledges funding from the Research Council of Norway: 339399 and 335582. This work was also supported by a Research Grant from HFSP (Ref.-No: RGP007/2026) to M.C.

## AUTHOR CONTRIBUTIONS

Conceptualization: A.M., I.C., M.C., F.R. ; Methodology: A.M., O.T., C.P., L.R., A.S., I.C., M.C.,F.R.; Data curation: A.M., O.T., M.C. F.R.; Investigation: A.M., O.T., M.C. F.R. ; Visualization: A.M, O.T., M.C., F.R. ; Resources: C.P., L.R; I.C., M.C., F.R. ; Funding acquisition: C.P., I.C., M.C., F.R., ; Project administration: I.C., M.C., F.R. ; Supervision: I.C., M.C., F.R. ; Writing – original draft: A.M., M.C.,F.R. ; Writing – review and editing: A.M., O.T. C.P., L.R., A.S., I.C., M.C.,F.R.

## Notes

### Competing Interest Statement

The authors have declared no competing interest.

