## Supplementary Material for "Morphological and Behavioral Analyses Reveal Complex Responses to Cellulose Nanofibers and Venlafaxine in *Ciona* spp"

* corresponding authors: [m.chatzigeorgiou@imperial.ac.uk](mailto:m.chatzigeorgiou@imperial.ac.uk): [filomena.ristoratore@szn.it](mailto:filomena.ristoratore@szn.it)

**Results**

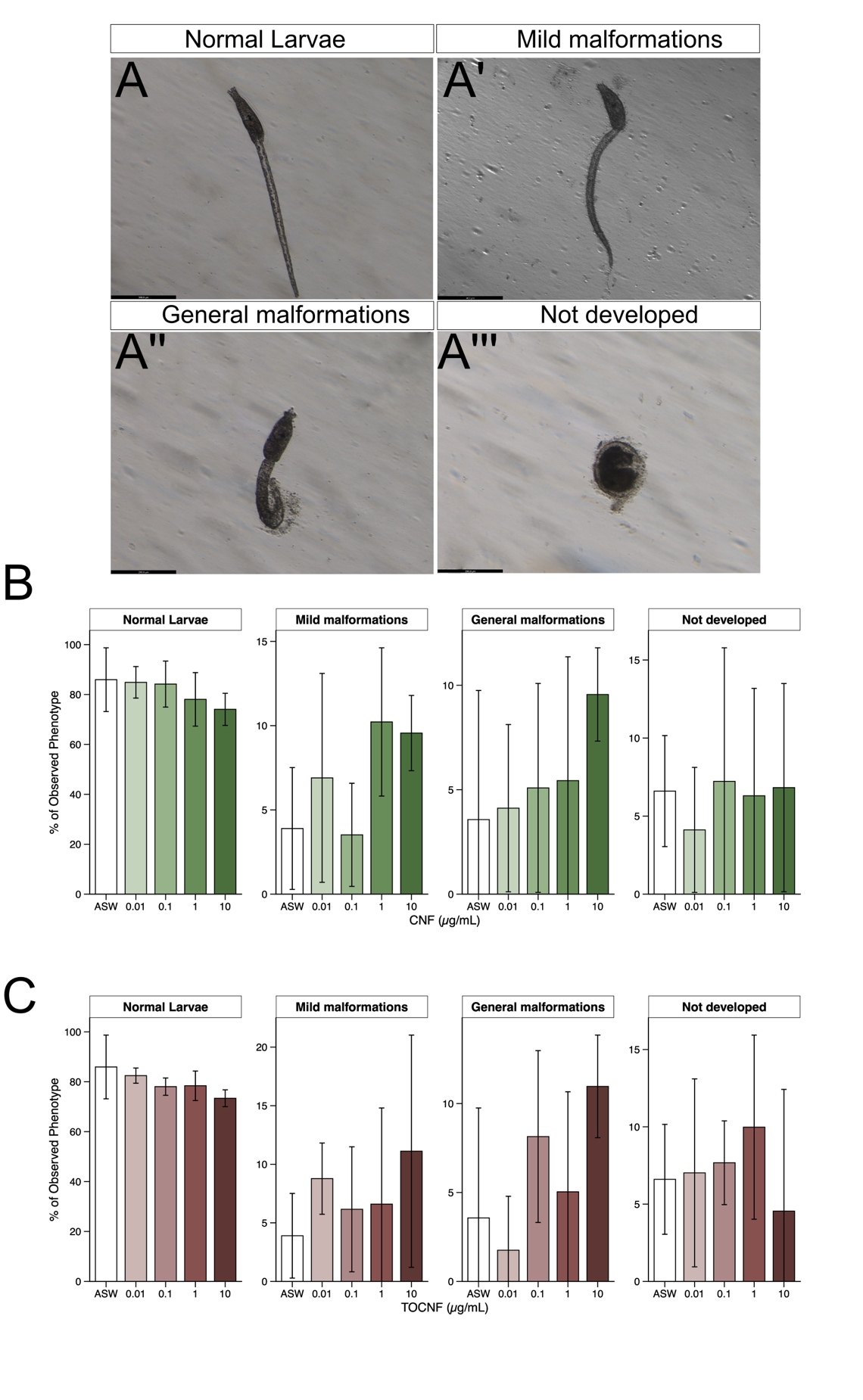

**Figure S1. Effects of single CNF and TOCNF exposure on larval development and morphology of *C. intestinalis*.** (A–A‴) Representative images of the observed larval phenotypes: normal larva (A), larva displaying mild malformations (A′), larva displaying general malformations (A″), and not-developed larva (A‴). (B) Percentage (%) of normal larvae and larvae displaying mild malformations, general malformations, or no development following exposure to CNF at increasing concentrations (0.01, 0.1, 1, and 10 µg/mL). (C) Percentage (%) of normal larvae and larvae displaying mild malformations, general malformations, or no development following exposure to TOCNF at increasing concentrations (0.01, 0.1, 1, and 10 µg/mL). Data are expressed as mean ± SD. Statistical analysis was performed using the Kruskal–Wallis test, with statistical significance set at *p* < 0.05. No statistically significant differences were observed. (1 µg/mL)

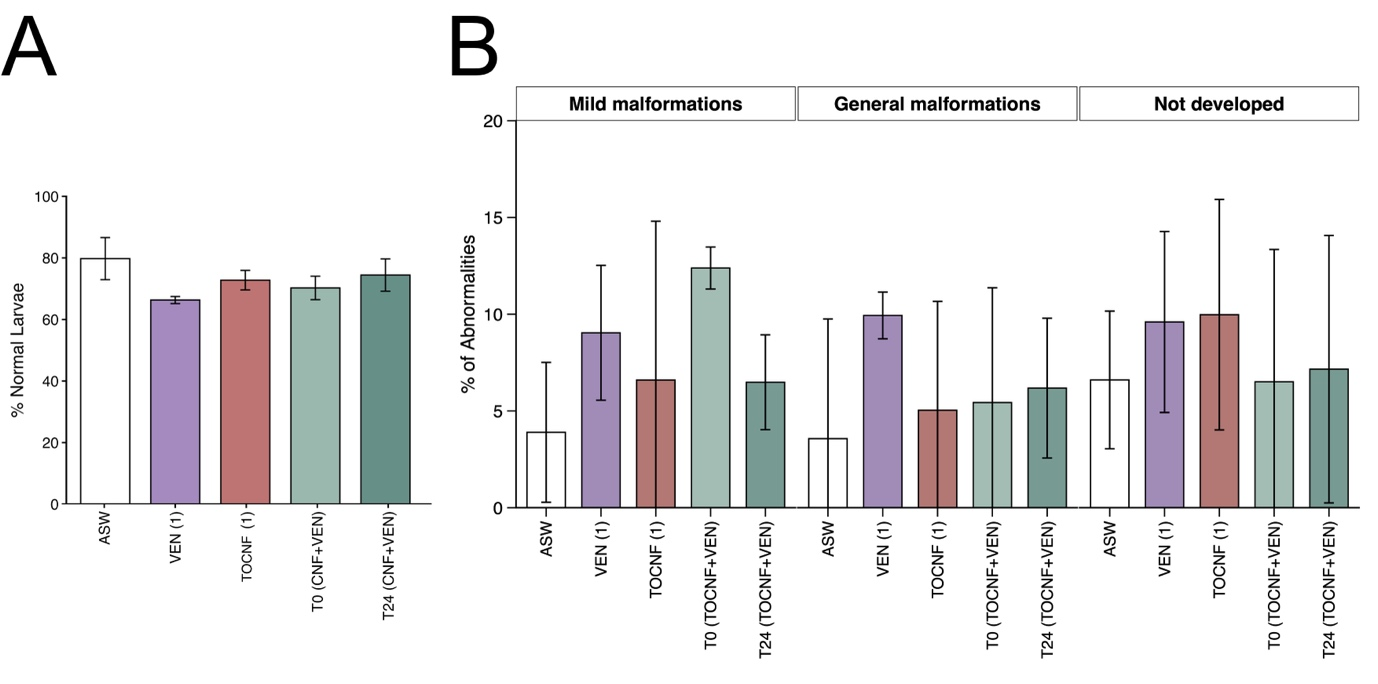

**Figure S2. Effect of VEN, CNF and TOCNF+VEN on *Ciona intestinalis embryo development*.** (A) The percentage (%) of normal larvae exposed to VEN (1 µg/mL), TOCNF (1 µg/mL), and TOCNF+VEN (1 µg/mL) at T0 and T24. (B) The percentage (%) of larvae displaying mild malformations, general malformations, or failure to develop following exposure to VEN, TOCNF, and TOCNF+VEN at T0 and T24. T0 refers to exposure without preincubation, whereas T24 refers to exposure following 24 h of preincubation. Data are expressed as mean ± SD. Statistical analysis was performed using the Kruskal–Wallis test followed by Dunn’s post hoc test. Statistical significance was set at p ≤ 0.05. No statistically significant differences were observed.

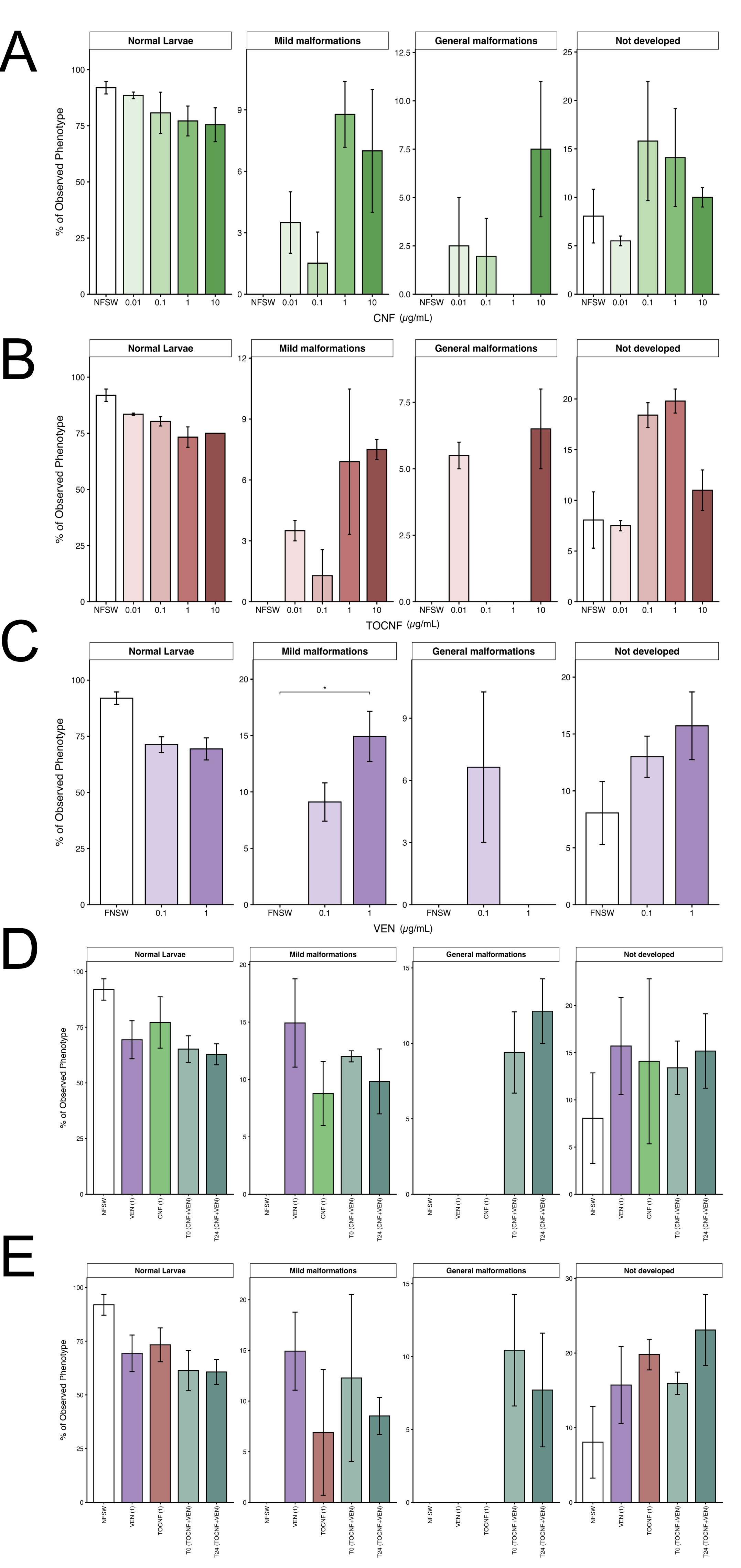

**Figure S3. Effects of single and combined contaminant exposure on larval development of *C. robusta*.** Embryos were exposed to the different treatments from the 2-cell stage until 18 hours post-fertilization (hpf), when developmental phenotypes were evaluated and classified as normal larvae, mild malformations, general malformations, or not developed. (A) Percentage (%) of observed phenotypes following exposure to CNF at 0.01, 0.1, 1, and 10 µg/mL. (B) Percentage (%) of observed phenotypes following exposure to TOCNF at 0.01, 0.1, 1, and 10 µg/mL. (C) Percentage (%) of observed phenotypes following exposure to VEN at 0.1 and 1 µg/mL. (D) Percentage (%) of normal larvae, mildly malformed larvae, generally malformed larvae, and not-developed individuals following exposure to VEN (1 µg/mL), , CNF (1 µg/mL), or CNF+VEN (1 µg/mL) mixtures at T0 and T24. (E) Percentage (%) of normal larvae, mildly malformed larvae, generally malformed larvae, and not-developed individuals following exposure to VEN (1 µg/mL), TOCNF (1 µg/mL), or TOCNF+VEN (1 µg/mL) mixtures at T0 and T24. T0 refers to exposure without preincubation, whereas T24 refers to exposure following 24 h of preincubation.Data are expressed as mean ± SD. Statistical analysis was performed using the Kruskal–Wallis test followed by Dunn’s post hoc test. Statistical significance was set at p ≤ 0.05. *p < 0.05.

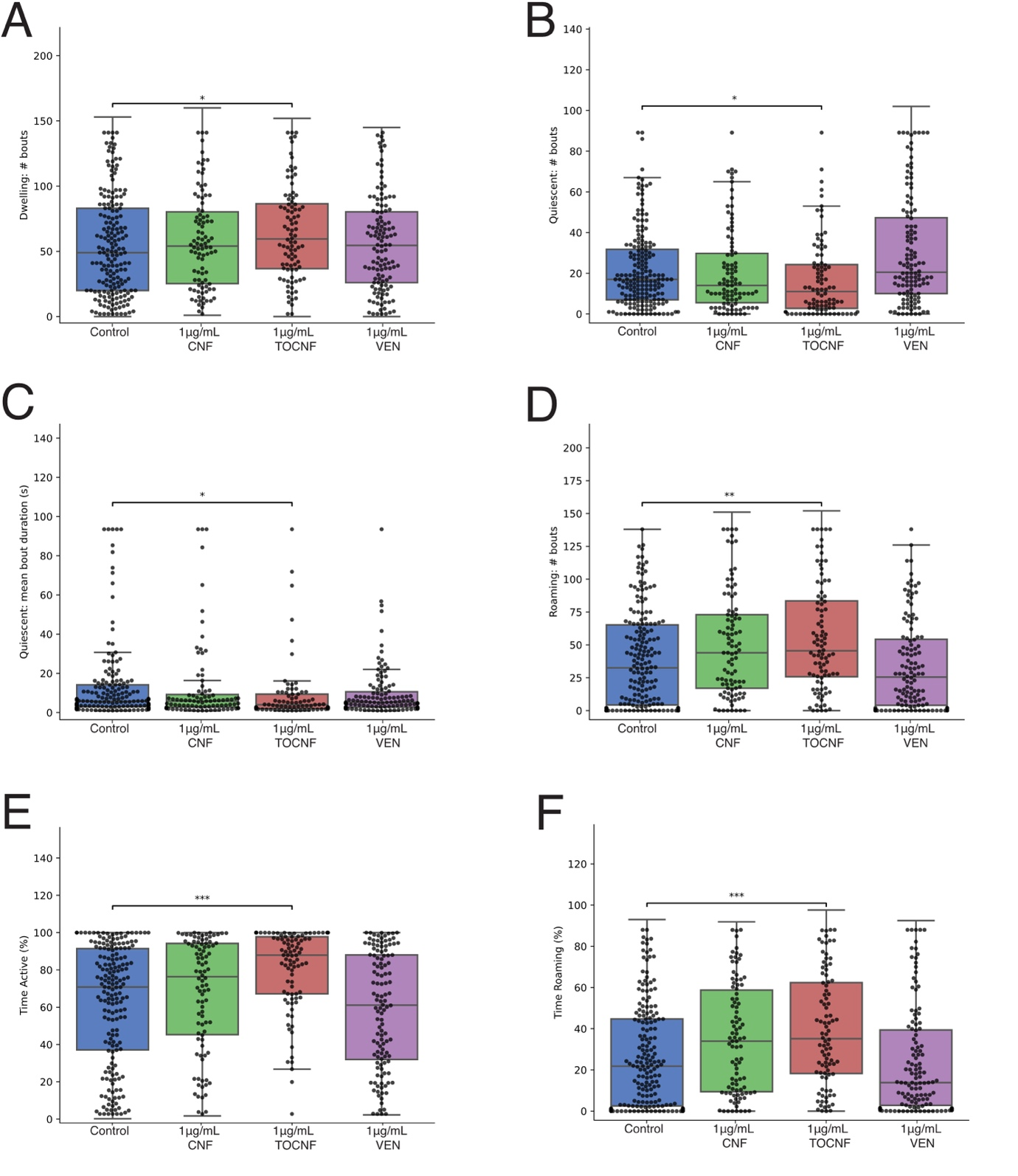

**Figure S4. Effects of CNF, TOCNF and VEN at 1 µg/mL on behavioral-state parameters.** (A) Number of dwelling bouts; (B) number of quiescent bouts; (C) mean quiescent bout duration; (D) number of roaming bouts; (E) percentage of time spent active; and (G) percentage of time spent roaming in control organisms and organisms exposed to 1 µg/mL CNF, 1 µg/mL TOCNF and 1 µg/mL VEN. Individual data points are shown together with box plots representing the distribution of the data. Pairwise comparisons between each treatment group and the control were performed using two-sided Mann–Whitney U tests. Statistical significance was set at p ≤ 0.05. Exact p-values are reported where applicable; p < 0.05, *p < 0.01, **p < 0.001.

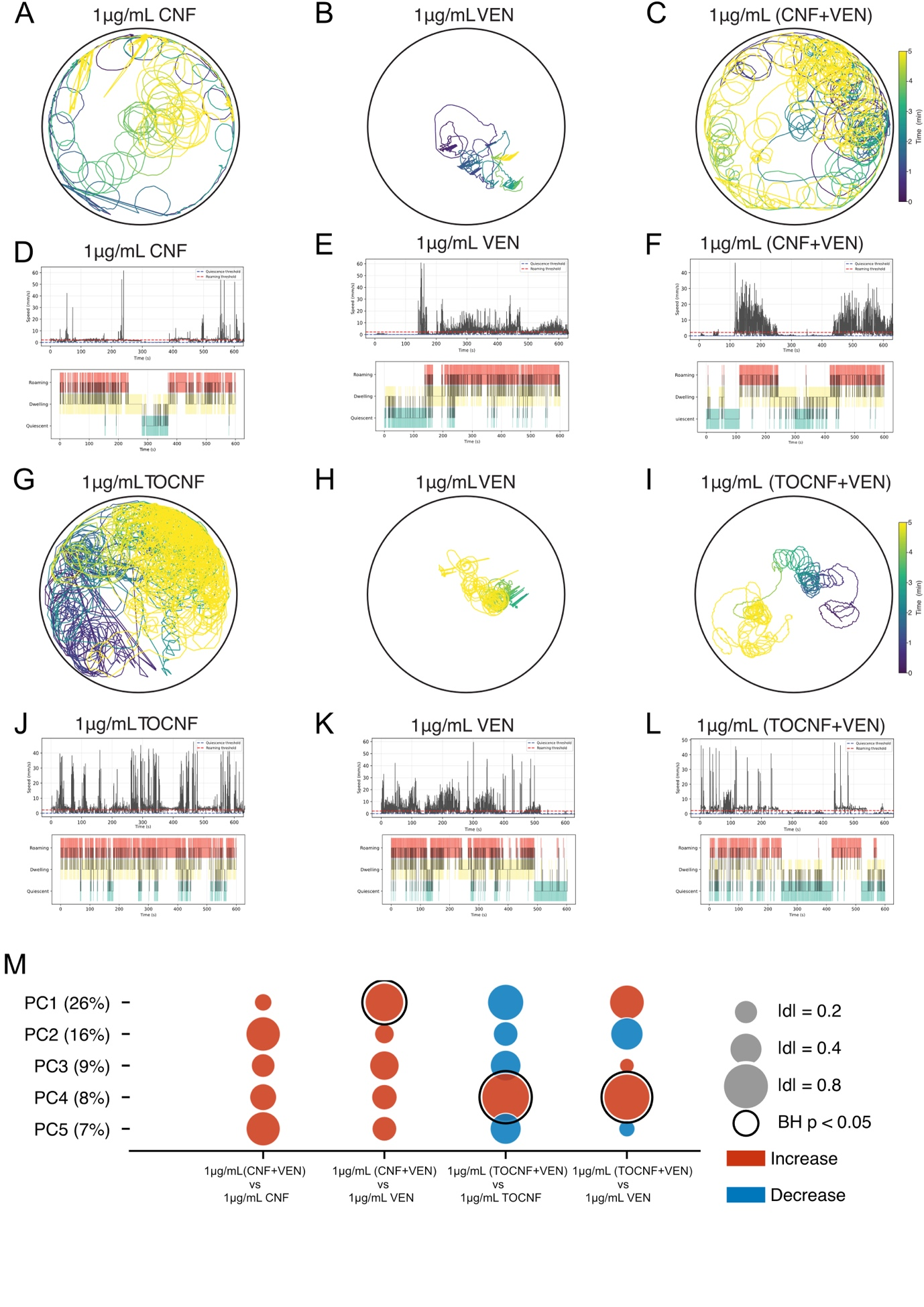

**Figure S5. Effects of combined exposure to CNF or TOCNF with VEN at 1 µg/mL on locomotor behavior and movement patterns.** (A–C) Representative movement trajectories of organisms exposed to 1 µg/mL CNF (A), VEN (B), CNF + VEN (C), TOCNF (D), VEN (E), and TOCNF + VEN (F), illustrating differences in spatial exploration and arena occupancy among exposure conditions. (D-F) Representative speed profiles and corresponding behavioral-state sequences for CNF (D), VEN (E), CNF + VEN (F). Speed traces are shown together with the quiescence and roaming thresholds, while the lower panels indicate transitions among quiescent, dwelling and roaming states over time. (G–I) Representative movement trajectories of organisms exposed to 1 µg/mL TOCNF (G), VEN (H), and TOCNF + VEN (I), illustrating differences in spatial exploration and arena occupancy among exposure conditions. (J–L) Representative speed profiles and corresponding behavioral-state sequences for , TOCNF (J), VEN (K), and TOCNF + VEN (L). Speed traces are shown together with the quiescence and roaming thresholds, while the lower panels indicate transitions among quiescent, dwelling and roaming states over time. (M) Effect-size analysis of locomotor behavior comparing combined exposure to CNF + VEN or TOCNF + VEN with the corresponding single-compound exposures at 1 µg/mL. The bubble plot shows changes in the first five principal components (PC1–PC5), which explain 26%, 16%, 9%, 8%, and 7% of the total variance, respectively. Red bubbles indicate positive effect sizes, whereas blue bubbles indicate negative effect sizes relative to the corresponding single-compound exposure. Bubble size is proportional to the absolute magnitude of the effect size (|d|), and black outlines indicate statistically significant differences following Benjamini–Hochberg correction (BH-adjusted p < 0.05).

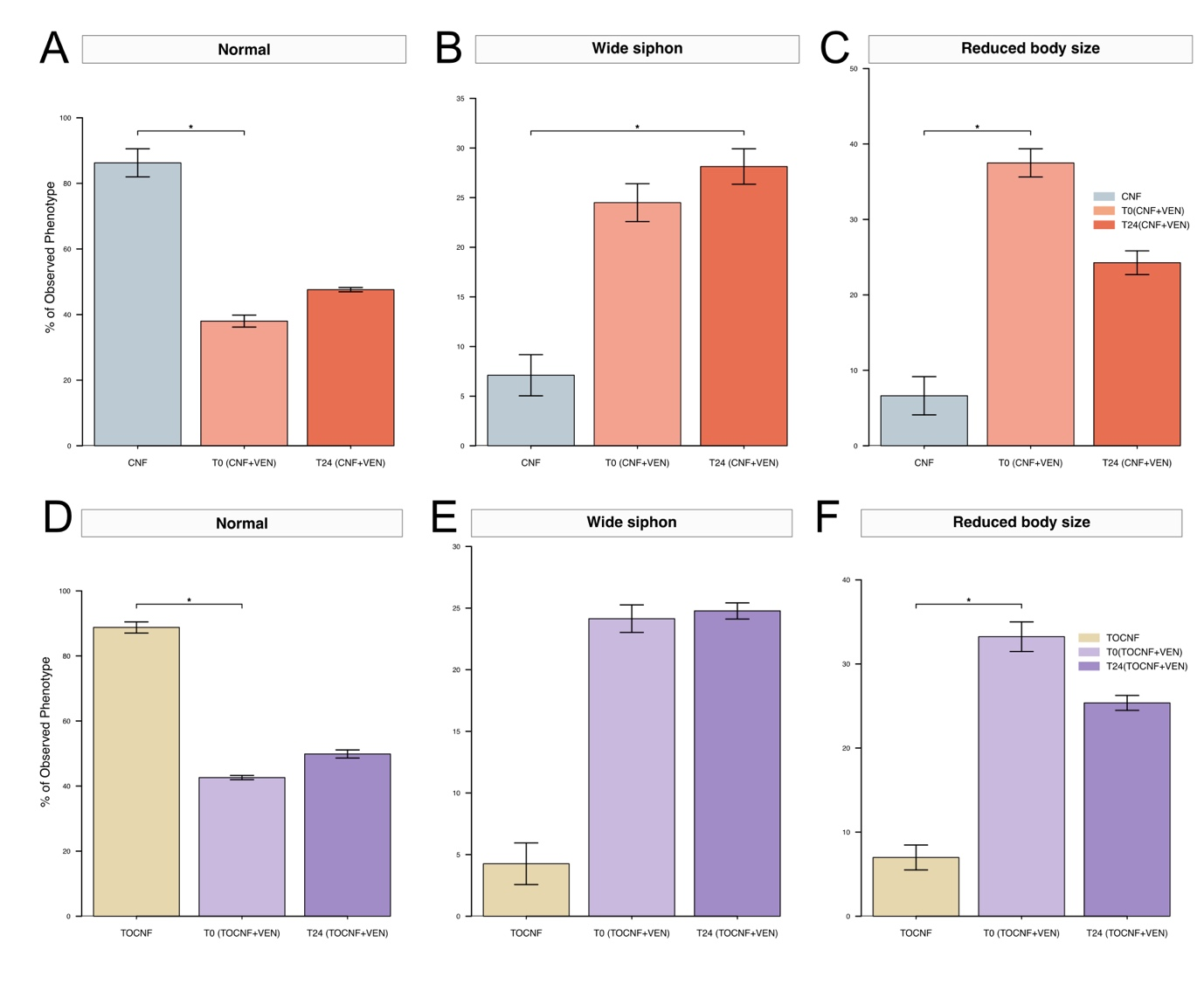

**Figure S6. Morphological responses of *C. intestinalis* juveniles to CNF and TOCNF alone or in combination with VEN.** (A–C) Comparison between juveniles exposed to CNF (1 µg/mL) alone and those exposed to CNF+VEN (1 µg/mL), either without preincubation (T0) or after 24 h of preincubation (T24). The percentage (%) of juveniles exhibiting normal morphology (A), wide siphon (B), or reduced body size (C) is reported, using CNF alone as the reference group. (D–F) Comparison between juveniles exposed to TOCNF (1 µg/mL) alone and those exposed to TOCNF+VEN (1 µg/mL), either without preincubation (T0) or after 24 h of preincubation (T24). The percentage (%) of juveniles exhibiting normal morphology (D), wide siphon (E), or reduced body size (F) is reported, using TOCNF alone as the reference group. Data are expressed as mean ± SD. Statistical analysis was performed using the Kruskal–Wallis test followed by Dunn’s post hoc multiple-comparison test. Statistical significance was set at p < 0.05. *p < 0.05.

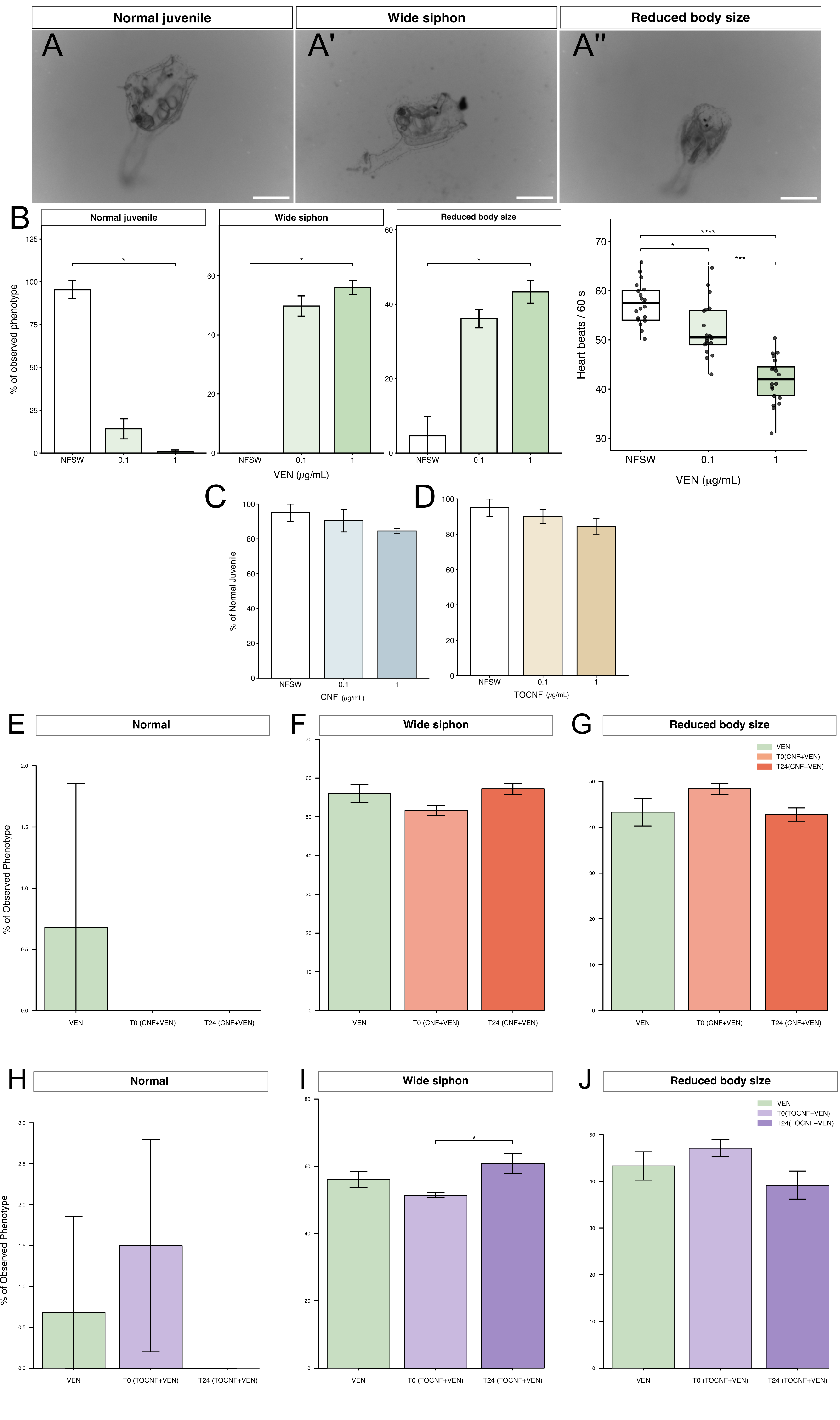

**Figure S7.** **Effect of CNF, TOCNF and VEN on *Ciona robusta* juvenile development.** (A–A″) Representative images of a normal juvenile (A) and juveniles displaying the main observed abnormalities, including wide siphon (A′) and reduced body size (A″). (B) Percentage (%) of normal juveniles following exposure to VEN (0.1 and 1 µg/mL); Percentage (%) of juveniles displaying a wide siphon or reduced body size following exposure to VEN (0.1 and 1 µg/mL); Heart rate, expressed as heartbeats per 60 s, in juveniles exposed to VEN (0.1 and 1 µg/mL). (C) Percentage (%) of normal juveniles exposed to VEN (1 µg/mL), CNF (1 µg/mL), or CNF+VEN (1 µg/mL) at T0 and T24. (D) Percentage (%) of juveniles displaying wide siphon or reduced body size following exposure to VEN (1 µg/mL) , CNF (1 µg/mL), or CNF+VEN (1 µg/mL) at T0 and T24. (E) Percentage (%) of normal juveniles exposed to VEN (1 µg/mL), TOCNF (1 µg/mL), or TOCNF+VEN (1 µg/mL) at T0 and T24. (F) Percentage (%) of juveniles displaying wide siphon or reduced body size following exposure to VEN (1 µg/mL), TOCNF (1 µg/mL), or TOCNF+VEN (1 µg/mL) at T0 and T24. Data are expressed as mean ± SD. Statistical analysis was performed using the Kruskal–Wallis test followed by Dunn’s post hoc multiple-comparison test. Statistical significance was set at p < 0.05. *p < 0.05, **p < 0.01, ***p < 0.001, ,*** *p < 0.0001. Scale Bar 200 µm.

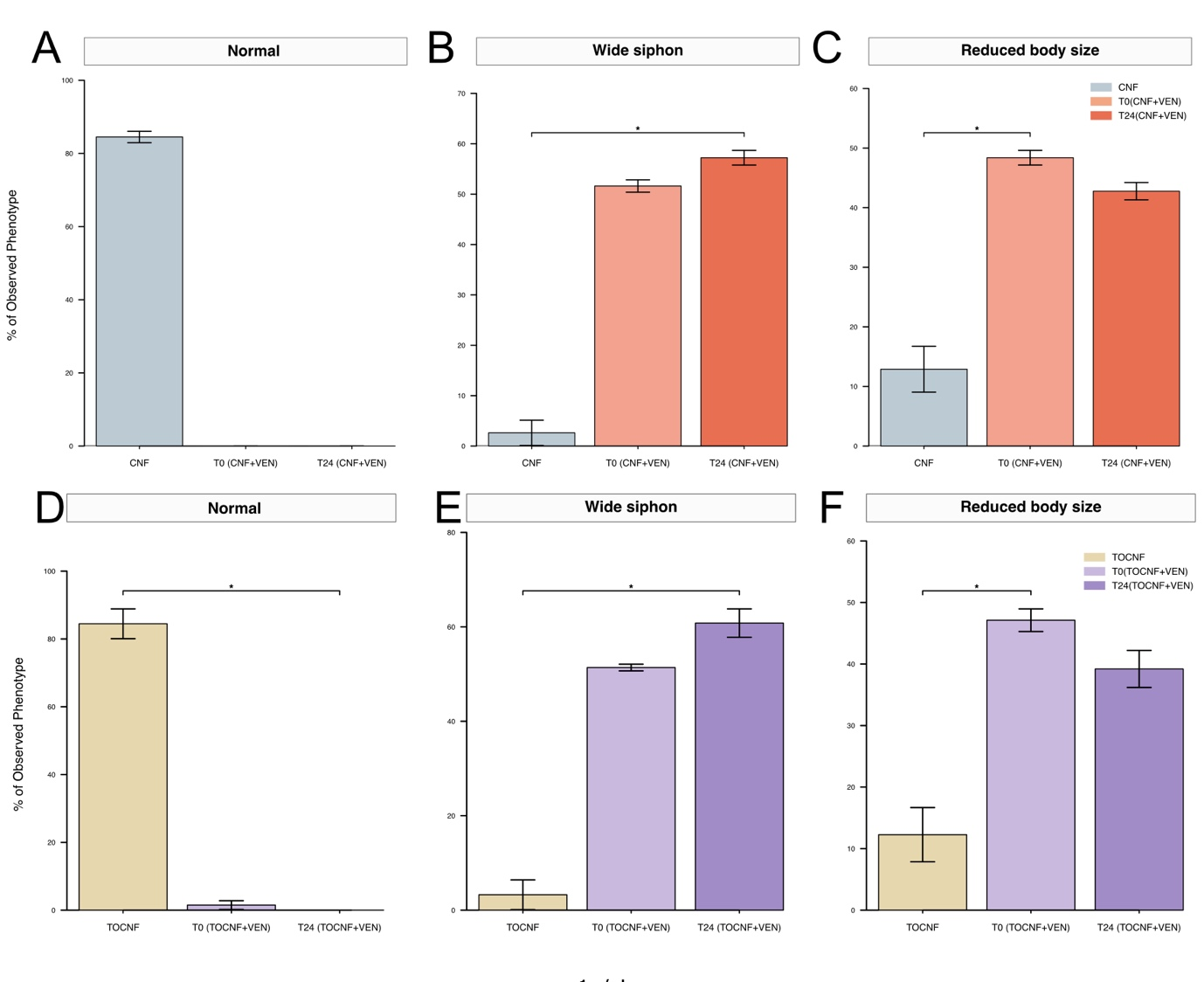

**Figure S8. Morphological responses of *C. robusta* juveniles to CNF and TOCNF alone or in combination with VEN.** (A–C) Comparison between juveniles exposed to CNF alone and those exposed to CNF+VEN, either without preincubation (T0) or after 24 h of preincubation (T24). The percentage (%) of juveniles exhibiting normal morphology (A), wide siphon (B), or reduced body size (C) is reported, using CNF alone as the reference group. (D–F) Comparison between juveniles exposed to TOCNF alone and those exposed to TOCNF+VEN, either without preincubation (T0) or after 24 h of preincubation (T24). The percentage (%) of juveniles exhibiting normal morphology (D), wide siphon (E), or reduced body size (F) is reported, using TOCNF alone as the reference group. Data are expressed as mean ± SD. Statistical analysis was performed using the Kruskal–Wallis test followed by Dunn’s post hoc multiple-comparison test. Statistical significance was set at p < 0.05. *p < 0.05.

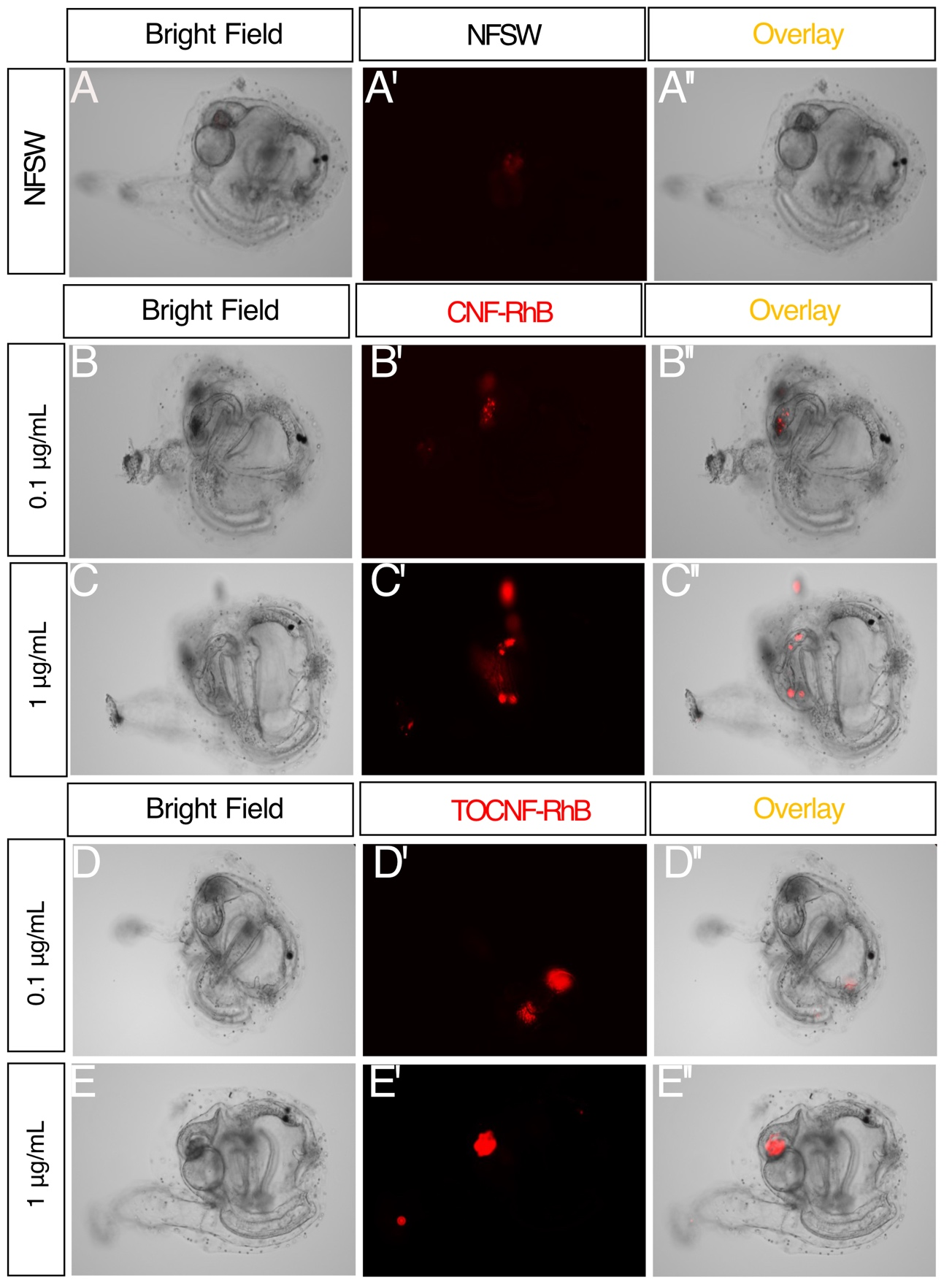

**Figure S9. Uptake of CNF/TOCNF-RhB on *C. robusta* juvenile.** (A-A’’)Fluorescence microscopy images of juvenile control in NFSW; (B-B’’) Fluorescence microscopy images of juvenile exposed to 0.1 µg/mL of CNF; (C-C’’) Fluorescence microscopy images of juvenile exposed to 1 µg/mL of CNF. (D-D’’) Fluorescence microscopy images of juvenile exposed to 0.1µg/mL of TOCNF; (E-E’’)Fluorescence microscopy images of juvenile exposed to 1 µg/mL TOCNF**.**

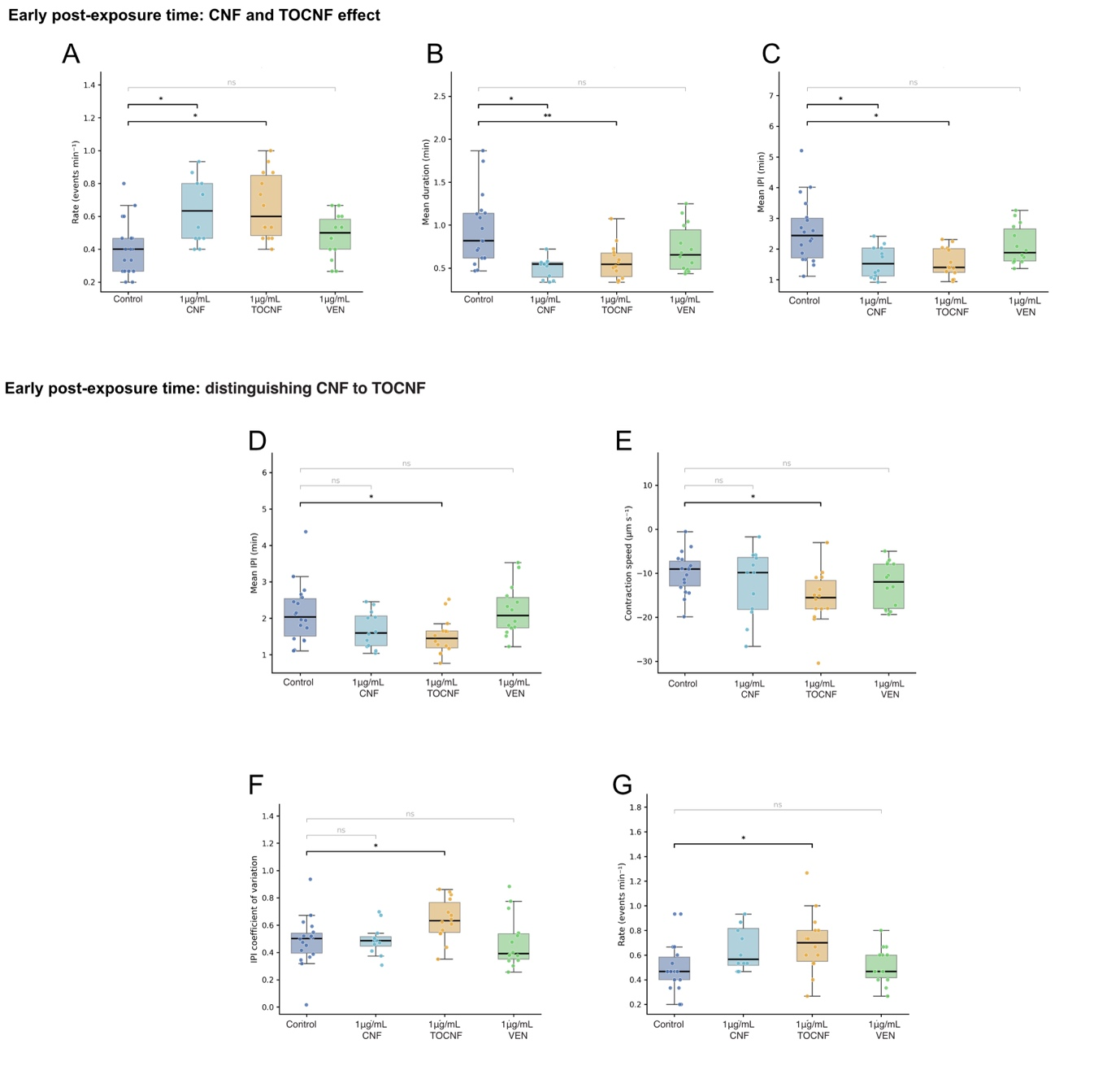

**Fig. S10. Effects of CNF, TOCNF and VEN on contraction-related parameters during the early post-exposure period.** Early post-exposure effects shared by CNF and TOCNF were assessed through (A) contraction rate for all contractions based on oral siphon width, (B) contraction duration for all contractions based on atrial siphon width, and (C) inter-contraction interval for all contractions based on oral siphon width. Parameters showing significant effects of TOCNF but not CNF included (D) inter-contraction interval for all contractions based on atrial siphon width, (E) contraction speed of oral siphon width, (F) contraction regularity, with higher values indicating greater irregularity, for all contractions based on atrial siphon width, and (G) contraction rate for all contractions based on atrial siphon width. Individual data points are shown together with box plots representing the distribution of the data. Pairwise comparisons between each treatment group and the control were performed using two-sided Mann–Whitney U tests. Statistical significance was set at p ≤ 0.05. Asterisks indicate statistically significant differences (*p < 0.05, **p < 0.01), while ns indicates non-significant differences.

**Materials and Methods**

**Reagents and equipment**

All reagents used for the synthesis of CNF and TOCNF were purchased from Sigma-Aldrich (Milan, Italy). FiberCare R endoglucanase was kindly provided by Novozymes (Bagsværd, Denmark). CNF and TOCNF were produced from cotton linter sheets supplied by the Bartoli Paper Mill (Capannori, Lucca, Italy).

Deionized water was generated using a Millipore Elix® purification system equipped with Progard® S2 ion-exchange resins. Additional equipment used during the synthesis and processing procedures included a Branson Sonifier 250 fitted with a 6.5 mm probe tip, an SP Scientific BenchTop Pro lyophiliser, a GEA Niro Soavi NS3006 Land high-pressure homogeniser, and a PFI refiner compliant with the UNI EN ISO 5264-2:2011 standard ^1^.

**Synthesis and characterization of CNF and TOCNF in in MilliQ, ASW and NFSW**

Both CNF and TOCNF were prepared following the procedures previously described ^2^; ^3^. CNF underwent enzymatic pretreatment of a previously refined aqueous cellulose suspension (2% w/w). This step was performed using Endoglucanase FiberCare R (0.1 mg g⁻¹), while maintaining the suspension under magnetic stirring at 50 °C for 1 h. At the end, the suspension was filtered, and the recovered cellulose was redispersed in deionized water to reach a concentration of 10% w/w before undergoing a second refining step, where a 2% w/w pre-treated cellulose was subjected to high-pressure homogenization. The obtained CNF suspension freeze-dried, resulting in a white powder.

TOCNF were obtained by subjecting cellulose to a TEMPO-mediated oxidation process. For this purpose, cotton linters pulp was dispersed in a reactor containing TEMPO (0.22 g, 1.38 mmol) and KBr (1.54 g, 12.9 mmol), adjusting the system to a final volume of 570 mL and a cellulose concentration of 2% w/w. The oxidation process was started by gradually introducing an aqueous NaClO solution (12.5% w/w, 43.7 mL) dropwise while maintaining vigorous magnetic stirring. Throughout the reaction, the pH was continuously monitored and kept above 10.5–11 through the addition of small aliquots of 4 M NaOH solution. After reacting overnight, the suspension was acidified by introducing 5 mL of 12 M HCl solution. The resulting TEMPO-oxidized cellulose fibers were recovered by filtration and subsequently redispersed in deionized water to achieve a concentration of 2% w/w. The suspension was then treated with an immersion ultrasonifier for 5 min to facilitate fibrillation, leading to the formation of a stable TOCNF suspension. Finally, freeze-drying was performed to remove water and recover TOCNF in the form of a pale yellowish powder. The carboxyl group content of the TOCNF cellulose backbone was quantified by titration with NaOH, employing phenolphthalein as a colorimetric indicator. Rhodamine B (RhB)-labeled CNF and TOCNF were additionally prepared to enable the monitoring of their uptake after in vivo exposure. The detailed experimental procedure for RhB grafting is reported in ^2^.

**Uptake of labeled CNF and TOCNF**

Juveniles of *C. robusta* at the stage 4 were placed in 6-well plates in NFSW and exposed to RhB-labelled CNF and TOCNF (0.1 and 1 μg/mL) for 24 hours. The presence of labeled fibers was examined using a Zeiss Apotome microscope.

**Image analysis**

*Ciona intestinalis* larvae and juveniles treated with CNF, TOCNF and VEN were imaged using the Leica M165 FC Microscope. Juveniles of *C. robusta* were imaged by brightfield light microscopy (Zeiss Axio Zoom V16). Uptake and clearance of CNF-RhB and TOCNF-RhB were visualized by fluorescent light microscopy (Zeiss Apotome). Images were edited with Adobe Photoshop, Adobe Illustrator (Adobe Inc., San Jose, CA, USA) and Canva (2026),*Affinity* (Build 5004).

**Larval experimental design for behavioral analyses**
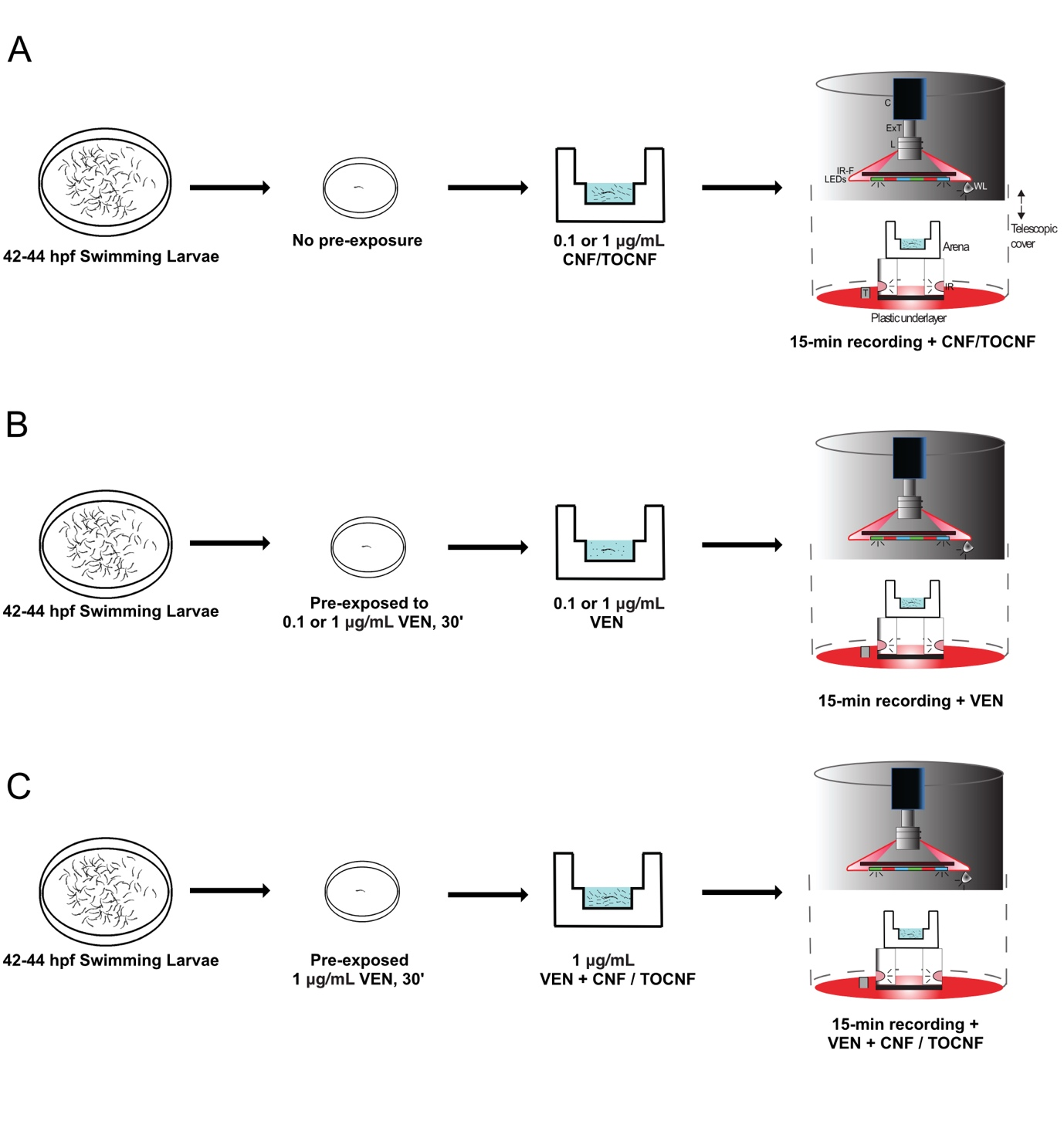

**Figure S11. Experimental setup for acute behavioral exposure and recording of individual *Ciona* swimming larvae.** (A) At 42–44 hpf, individual swimming larvae were transferred directly to the recording arena without prior exposure and directly exposed to CNF or TOCNF (0.1 or 1 µg/mL) during a 15-min behavioral recording. (B) For VEN exposure, individual larvae were pre-exposed to 0.1 or 1 µg/mL VEN for 30 min and subsequently transferred to the recording arena, where behavior was recorded for 15 min in the presence of the corresponding VEN concentration. (C) For combined exposure, individual larvae were pre-exposed to VEN (0.1 or 1 µg/mL) for 30 min and subsequently transferred to the recording arena containing VEN in combination with CNF or TOCNF for a 15-min behavioral recording. Each larva was recorded individually, with one larva tested per recording session. Behavioral recordings were performed using a vertically mounted camera positioned above the arena, with infrared illumination from below and the arena enclosed by a telescopic cover to standardize recording conditions. Modified from ^4^.

**Data preprocessing**

*Larvae*

Raw position estimates with a DeepLabCut likelihood score below 0.99 were excluded from the analysis and treated as missing values. The remaining coordinates were then checked for spatial outliers using a filter based on the interquartile range, applying a threshold of 2 times the IQR for each body part in every frame. Sudden displacements between frames exceeding 100 pixels were also discarded, as these were considered likely tracking artefacts. For each frame, the centre of mass of the larva was calculated as the average position of all valid keypoints. Finally, the coordinate data were downsampled from 30 to 6 frames per second using a resampling factor of 5, and the last 10 min of each recording were retained for analysis.

*Adult*

For each individual, six morphometric time series were generated from the posture estimation data: (i) whole-body polygon area, (ii) width of the oral siphon opening, (iii) width of the atrial siphon opening, (iv) oral siphon area, (v) atrial siphon area and (vi) mantle area. The polygonal areas were estimated using the ‘shoelace’ formula for polygons with fixed reference points, whilst for polygons with variable reference points the Shapely geometric library was used, after the reference points had been arranged according to their polar angle around the centre of mass.

Each time series was subsequently processed through a multi-step pipeline.

Median normalisation: each trace was scaled to its temporal median, so that values were centred around 1.0 and relative differences in absolute body size between individuals were reduced. Values outside the predefined biological ranges listed in Table S1 were truncated, while values at or below the lower threshold were treated as missing. The resulting traces were then smoothed using a moving average filter with a 5-frame window.

Trend extraction: an additive seasonal decomposition with a period of 50 frames was used to extract the slow contraction-relaxation component and reduce the contribution of high-frequency fluctuations. The trend signal was inverted so that contraction events were represented as positive peaks. Individuals with fewer than 100 valid trend frames, corresponding to twice the decomposition period, were removed from the dataset.

Trend clean-up: missing values introduced at the start of the time series by the decomposition procedure were reconstructed by back-extrapolation over the first 25 frames. Internal gaps of up to 200 consecutive frames were filled using linear interpolation. Time series that, after this cleaning phase, retained less than 20% of valid frames were discarded. To ensure comparability between morphometric variables, only individuals with valid data across all six channels were retained for subsequent analyses.

Z-score normalisation: the cleaned trend for each individual was finally standardised to mean zero and unit variance using TimeSeriesScalerMeanVariance from tslearn, allowing all individuals to be analysed on a shared scale for subsequent event detection.

**Larval behavioural feature extraction**

For each larva, the following quantitative metrics were calculated, grouped into three conceptual categories: kinematic metrics, which describe the dynamics of movement; arena-level metrics, which describe the use of space and exploratory behaviour; and behavioural state metrics, derived from the three-state activity classifier described in the next section. All features were calculated over the 10-minute observation window under consideration. Frame-wise kinematic metrics were summarised per animal as the 90th percentile over time. The 90th percentile was chosen because many larvae were inactive for long periods, and it reflects peak locomotor capacity better than the mean; means and 10th percentiles were analysed as supplementary summaries. Arena-level metrics were computed in non-overlapping 15-s windows and averaged per animal. Skeleton-based curvature and peculiarity were estimated separately for each experiment, applying the Savitzky-Golay filter only within each individual recording, so that the smoothing window did not overlap between subjects.

| **Category** | **Feature** | **Definition** |
| --- | --- | --- |
| **Kinematic features** | **Speed (mm s⁻¹)** | Instantaneous swimming speed from frame-to-frame displacement of the centre of mass, converted from pixels to millimetres. |
|  | **Angular acceleration (deg s⁻²)** | Rate of change of angular velocity; high absolute values indicate abrupt heading changes. |
|  | **Curvature (a.u.)** | Mean absolute curvature of the body midline derived from a Savitzky-Golay-smoothed skeleton (window = 15, polynomial order = 2),  applied only to valid (non-missing) keypoints within each frame. |
|  | **Tortuosity (dimensionless)** | Ratio of path length to net displacement over a 3-s sliding window. A value of 1 indicates straight swimming; higher values indicate a more convoluted path. |
|  | **Net displacement 3 s (mm)** | Straight-line displacement over a 3-s sliding window, separating net translocation from in-place oscillation. |
| **Arena-level features** | **Wall fraction (proportion)** | Fraction of time spent in the outer 35% of the arena radius. Elevated values indicate thigmotaxis, i.e. a preference for boundaries associated with stress or anxiety-like behaviour. |
|  | **Anisotropy (dimensionless)** | Ratio of the largest to the smallest eigenvalue of the position covariance matrix. Values near 1 indicate isotropic exploration; high values indicate strongly directional movement. |
|  | **Winding (full rotations)** | Cumulative angular rotations of the movement direction vector over a time window. High winding indicates circular swimming. |
| **Behavioural state features** | **Transition rate (min⁻¹)** | Number of state transitions per minute. |
|  | **Dwelling #bouts** | Number of continuous dwelling episodes. A dwelling bout was defined as a continuous period during which swimming speed remained between the quiescence threshold and the roaming threshold. |
|  | **Dwelling bout duration (s)** | Mean duration of consecutive dwelling episodes. |
|  | **Quiescent #bouts** | Number of continuous quiescent episodes. A quiescent bout was defined as a continuous period during which swimming speed remained below dwelling threshold. |
|  | **Quiescent bout duration (s)** | Mean duration of consecutive quiescent episodes. |
|  | **Roaming #bouts** | Number of continuous roaming episodes. A roaming bout was defined as a continuous period during which swimming speed remained above the roaming threshold. |
|  | **Roaming bout duration (s)** | Mean duration of consecutive roaming episodes. |
|  | **% Active** | Percentage of frames classified as dwelling or roaming. |
|  | **% Dwelling** | Percentage of frames with speed between the quiescence and roaming thresholds. |
|  | **% Quiescent** | Percentage of frames with speed below 0.05 mm s⁻¹. |
|  | **% Roaming** | Percentage of frames above the roaming threshold. |

**Table 1. Quantitative features used for larval behavioural analysis.**

**Larval behavioural state classification**

Each frame was classified into one of three mutually exclusive behavioural states based on the centre-of-mass speed. Frames with speeds below 0.05 mm s-1 were labelled as ‘quiescent’, whilst those exceeding the movement threshold were classified as ‘moving’. All remaining frames were assigned to the dwelling state. The roaming threshold was defined empirically as the median speed of all active frames (speed ≥ 0.05 mm s⁻¹), pooled across control larvae from all experimental batches, so that a single threshold, anchored to spontaneous activity in unexposed larvae, was applied identically to every batch.Before bout detection, isolated single-frame transitions surrounded by the same state were smoothed, and tracking gaps of up to two consecutive frames were filled. Only behavioural bouts lasting at least five consecutive frames, corresponding to >= 0.83 s, were retained for subsequent analysis.

**Adult Ciona contraction event detection**

Contraction events were identified separately in three signal channels: mantle area, oral siphon width, and atrial siphon width, using the corresponding z-scored trends. For each channel, the signal was further smoothed with a Savitzky-Golay filter, using a 20-frame window and a polynomial order of 1. A boundary marker was also applied to the first and last valid frames to avoid the detection of edge artefacts introduced by the decomposition procedure.

Peak detection was performed using “scipy.signal.find_peaks” for peaks with minimum peak prominence 0.7 z-score units, minimum inter-peak distance 5 frames, corresponding to 1.25 s, and minimum peak width of 5 frames.

Each detected peak was assigned to one of two contraction classes. Peaks with a height greater than 60% of the maximum peak height for that individual and metric were classified as full contractions, whereas the remaining peaks were classified as half contractions. Contraction duration was measured as the interval between the left and right interpolated peak-width positions.

Quiescence periods were defined as time intervals in which the binary event mask was zero and the smoothed signal remained below the individual’s temporal median plus a tolerance of 0.6 z-score units.

**Adult Ciona unified state classification**

A unified behavioural state was defined for each frame by applying a majority-voting approach across the three signal channels: mantle area, oral siphon width, and atrial siphon width. Frames were classified as Full Contraction when all three channels independently detected a full contraction event. Frames were classified as Half Contraction when at least one channel detected a contraction event, either full or half, but the criterion for full contraction was not satisfied. All remaining frames were assigned to Quiescence. Consecutive frames belonging to the same state were then combined into continuous bouts, generating a frame-by-frame ethogram for each individual.

**Adult Ciona morphometric features**

The following quantitative features were calculated for each individual and for each contraction category: all contractions, full contractions only, and half contractions only.

| **Category** | **Feature** | **Definition** |
| --- | --- | --- |
| **Contraction features** | **Event count** | Total number of identified contraction events. |
|  | **Contraction rate (events min⁻¹)** | Number of contraction events normalised by the total recording duration. |
|  | **Inter-contraction interval, IPI (min)** | Mean time interval between consecutive contraction peaks. |
|  | **IPI coefficient of variation (dimensionless)** | Ratio between the standard deviation and the mean IPI; higher values indicate less regular contraction timing. |
|  | **Mean contraction duration (min)** | Average duration of contraction events, measured from contraction onset to offset. |
|  | **Contraction amplitude (µm)** | Peak-to-trough variation in the raw median-normalised metric during each contraction event. Values were converted from normalised units to micrometres using a physical calibration factor of 245 µm per normalised unit. |
|  | **Contraction speed (µm s⁻¹)** | Rate of change between contraction onset and peak. |
|  | **Relaxation speed (µm s⁻¹)** | Rate of change between contraction peak and offset. |
| **Behavioural state features** | **Full/half/quiescent fraction (proportion)** | Proportion of the recording time spent in each unified behavioural state. |
|  | **Duty cycle (proportion)** | Total proportion of time spent in any contraction state, including both full and half contractions. |

**Table 2. Quantitative features used for contraction and behavioural-state analysis.**

Amplitude, contraction speed, and relaxation speed were derived from the median-normalised, non-z-scored time series to retain physical units. For each individual, mean values were then computed across all events belonging to the corresponding contraction category.

**Data quality control and outlier screening**

*Larval*

Tracking quality control (likelihood, spatial and displacement filtering) was applied at the frame level, and within-animal outlying values (outside 1.5 × IQR of each animal’s time series) were set to missing before per-animal summaries were computed. Univariate tests used all available per-animal values without imputation. For the multivariate analysis only, remaining missing feature values (e.g., bout durations for animals that never entered a given state) were replaced by the median of the same batch and treatment group.

*Adult*

Individuals with fewer than 20% of frames containing valid trend data after the cleanup pipeline were excluded. To ensure cross-metric consistency, only individuals with valid data across all six morphometric channels were retained.
