## Supplementary material for "Morphological and Behavioral Analyses Reveal Complex Responses to Cellulose Nanofibers and Venlafaxine in *Ciona* spp": Supplemantary Data 20

### Supplementary Data 20

| Label | Combo | Partner | Dose_ug | n_alone | n_combo | n_PCs | centroid_distance | ci_lo | ci_hi | null_95pct | p_perm | p_perm_BH | sig |
|---|---|---|---|---|---|---|---|---|---|---|---|---|---|
| **CNF 1 + VEN 1 vs CNF 1** | CNF 1 AND VEN 1 | CNF alone | 1.0 | 94 | 31 | 5 | 0.9653 | 0.5899 | 1.7862 | 1.1859 | 0.1652 | 0.1652 | ns |
| **CNF 1 + VEN 1 vs VEN 1** | CNF 1 AND VEN 1 | VEN alone | 1.0 | 124 | 31 | 5 | 1.2875 | 762 | 2.1268 | 1.1618 | 0.0226 | 0.0301 | * |
| **TOCNF 1 + VEN 1 vs TOCNF 1** | TOCNF 1 AND VEN 1 | TOCNF alone | 1.0 | 92 | 33 | 5 | 1.4801 | 0.9858 | 2.2293 | 1.0777 | 3 | 0.0084 | ** |
| **TOCNF 1 + VEN 1 vs VEN 1** | TOCNF 1 AND VEN 1 | VEN alone | 1.0 | 124 | 33 | 5 | 1.5322 | 1.0714 | 2.3064 | 1.1628 | 0.0042 | 0.0084 | ** |

| Figure 4 | Combo | Partner | combo_changed | combo_total | alone_changed | alone_total | pct_combo | pct_alone | odds_ratio | p_fisher | p_fisher_BH |
|---|---|---|---|---|---|---|---|---|---|---|---|
| **CNF 1 + VEN 1 vs CNF 1** | CNF 1 AND VEN 1 | CNF alone | 7 | 33 | 0 | 33 | 21.2121 | 0.0 | inf | 11 | 0.0146 |
| **CNF 1 + VEN 1 vs VEN 1** | CNF 1 AND VEN 1 | VEN alone | 7 | 33 | 0 | 33 | 21.2121 | 0.0 | inf | 11 | 0.0146 |
| **TOCNF 1 + VEN 1 vs TOCNF 1** | TOCNF 1 AND VEN 1 | TOCNF alone | 10 | 33 | 5 | 33 | 30.303 | 15.1515 | 2.4348 | 0.2396 | 0.2396 |
| **TOCNF 1 + VEN 1 vs VEN 1** | TOCNF 1 AND VEN 1 | VEN alone | 10 | 33 | 0 | 33 | 30.303 | 0.0 | inf | 0.0009 | 0.0035 |
